# Macroclimate and microclimate drive contrasting thermal niche responses in insects

**DOI:** 10.64898/2026.12.25.776736

**Authors:** Julia Rothacher, Kerstin Pierick, Oliver Mitesser, Orsi Decker, Christian Ammer, Marc W. Cadotte, Nico Eisenhauer, Akira S. Mori, Michael Scherer-Lorenzen, Bernhard Schuldt, Dominik Seidel, Fons van der Plas, Clara Wild, Jörg Müller

## Abstract

Climate change is warming forest ecosystems, while climate-driven canopy loss can generate local warming of comparable magnitude. Yet, whether insect communities respond consistently to warming across macro- and microclimatic scales remains unclear. Here, we quantified realized thermal niches using the Species Temperature Index (STI) for 4,918 insect species from 385 families sampled throughout the flight season in a large-scale canopy disturbance experiment spanning an elevational gradient of more than 1,100 m across Germany. Communities at warmer, lower-elevation sites and later in the season were composed of species with warmer realized thermal niches. At the microclimatic scale, however, this pattern reversed: community niche position was on average 0.10 °C cooler in canopy gaps than in closed forest. STI was phylogenetically conserved, associated with independent physiological heat-tolerance estimates, and consistent with biophysical predictions based on body size and colour, both related to heat gain, supporting the use of realized thermal niches across scales. Our findings show that local microclimatic warming can drive insect community responses that differ fundamentally from macroclimatic expectations, cautioning against extrapolating broad-scale thermophilization patterns to local communities. Predicting biodiversity responses to local warming therefore requires explicit consideration of microclimatic heterogeneity, diel activity patterns and insect habitat use.

## Introduction

Temperature is a fundamental factor determining biodiversity. It shapes physiological performance and fitness, constraining where species can persist^1,2^. Insects, as ectotherms, are linked to local thermal environments, with cold-adapted species dominating in cool high-elevations and high-latitudes and warm-adapted species prevailing in warmer lowlands and the tropics^3,4^. Although climate-induced shifts in species ranges^4–6^, occupancy^7^ and microhabitat^8,9^ are well documented, it remains poorly understood whether the pattern of thermal community assembly generalizes across macro- and microclimatic scales.

Macroclimate in temperate regions is tied to a pronounced seasonality, accompanied by a substantial seasonal species turnover^10,11^ that reshapes the thermoregulatory trait composition of communities. Dragonfly and butterfly assemblages, for instance, are darker at the colder beginning and end of the flight season, but lighter during the warmer months ^10,12^, suggesting a seasonal filtering of community-level thermal strategies. Yet, whether these shifts in morphological thermoregulation are accompanied by a seasonal increase in the representation of species occupying warmer thermal niches remains unknown across the insect tree of life.

At finer spatial scales, vegetation structure or topography create distinct microhabitats that can buffer or amplify macroclimatic temperatures^13,14^. A dense forest canopy, for example, buffers understory temperatures, reducing mean temperatures by up to 1.7 °C relative to macroclimatic conditions^15^. Climate-driven increases in canopy disturbance^16^ have, in turn, been linked to the thermophilization of understory plant communities^17,18^, and to changes in forest arthropod communities^19–21^, including shifts in traits related to heat gain^22^. Yet, whether such structural changes similarly favour warm-adapted species in forest insect communities remains unclear.

Capturing community responses to thermal gradients requires a scalable approach to assess a species’ thermal affinity. At the species level, the Species Temperature Index (STI), calculated as the mean temperature across a species’ geographic distribution^23^, is widely used for this purpose. However, geographic distributions are shaped not only by temperature, but also by habitat availability, biotic interactions, dispersal limitation and historical processes^24^, while available occurrence records might further be affected by biases^25^. Consequently, such occurrence-derived measures may not reliably capture meaningful differences in the thermal positioning of co-occurring species^26^.

In insects, physiological thermal traits encompass a strong evolutionary structure^3^. Moreover, besides pigmentation^10^ also body size shapes the heat gain of ectotherms, including insects^27^. Thus, a size-dependent association between colour lightness and thermal niche position, as expected from biophysics^27^, and a phylogenetic pattern in thermal niche estimates would underscore their biological validity warranting a robust application across scales.

Here, we made use of a large-scale forest manipulation experiment spanning a 1,100-m elevational gradient in Central Europe. Across 234 broadleaf forest patches, we experimentally altered canopy cover through silvicultural interventions to create gap and non-gap treatments, and sampled insects throughout the peak flight season. This design captured pronounced thermal variation across macroclimatic, microclimatic and seasonal gradients, with warmer conditions at lower elevations, with progressing season, and in canopy gaps (**Supplementary Fig. 1, Supplementary Tab. 1**). We combined DNA metabarcoding, which identified thousands of species across the insect tree of life, with biomass measurements and realized thermal niche estimates. We evaluated whether these realized thermal niches capture biologically meaningful variation in insect thermal affinity by examining their phylogenetic signal and associations with body size and colour lightness. We then linked them at the community level to our spatial and temporal temperature gradients.

We expected a thermophilization of insect communities with (1) decreasing elevation, (2) seasonal progression from spring to summer and (3) the transition from closed forest to canopy gaps (**Fig. 1**).

**Figure 1.**
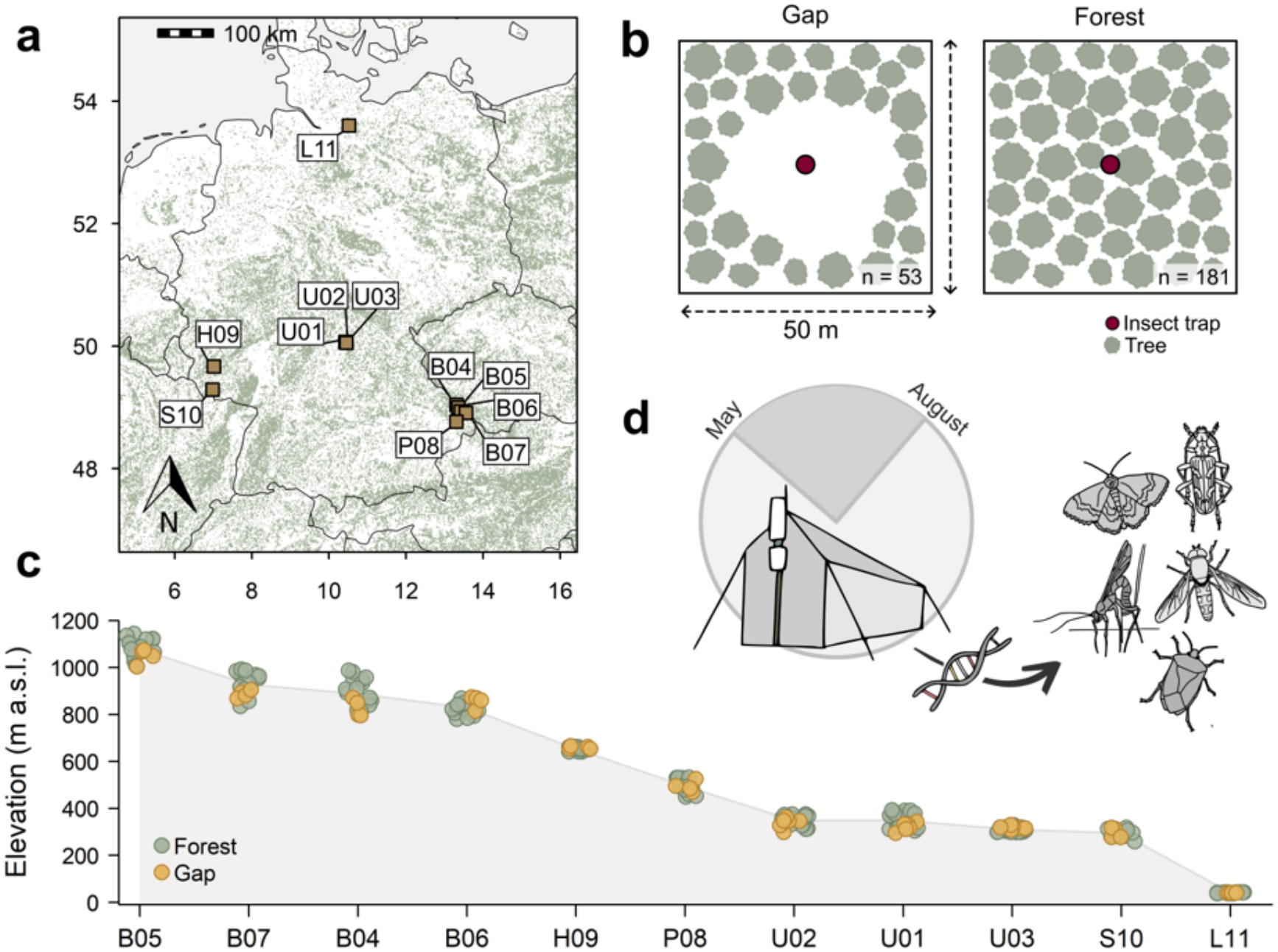
Experimental design to disentangle macroclimatic, microclimatic and seasonal thermal effects on forest insect communities. (a) Geographic distribution of 11 experimental forest sites of the BETA-FOR Research Unit located in temperate, broadleaf forests across Germany. (b) In each site, insects were sampled across gaps and forest patches. Experimental canopy gaps (∼30 m diameter; n = 53) altered microclimatic conditions compared to closed canopy forest (n = 181). (c) Forest sites span a broad elevational gradient, used as a proxy for macroclimatic variation. Points represent individual patches (orange = gap, green = forest). (d) Insect communities were assessed using Malaise traps and metabarcoding across the spring-to-summer transition (start of May – end of July), capturing seasonal variation of the thermal environment.

## Results

### Realized thermal niches reflect conserved physiological differences across insects

The realized thermal niche position of 4,918 insect species derived from occurrence records showed a clear phylogenetic signal (Pagel’s λ = 0.56, *P* < 0.001; **Fig. 2a**). Realized thermal niche position differed systematically among orders, with lowest values in Diptera and higher values in Coleoptera and Hemiptera (**Fig. 2b**). Ancestral trait reconstruction further suggested a decline in thermal niche position from older to younger clades, despite greater variation among younger lineages (**Supplementary Fig. 2**). Moreover, across 142 shared insect families, mean realized niche position was positively correlated with family-level heat-tolerance estimates from an independent dataset of insects from the Global South^3^ (Pearson’s *r* = 0.44, *P* < 0.001; **Supplementary Fig. 3**). Thermal niche breadth also showed a considerable phylogenetic signal (Pagel’s λ = 0.41, *P* < 0.001; **Fig. 2d**) and declined towards warmer niche positions (β = −0.01075 ± 0.00165 SE, t = −6.50, p < 0.001) (**Fig. 2c**). Among the major insect orders, Diptera exhibited the broadest thermal niches (**Fig. 2b**).

**Figure 2.**
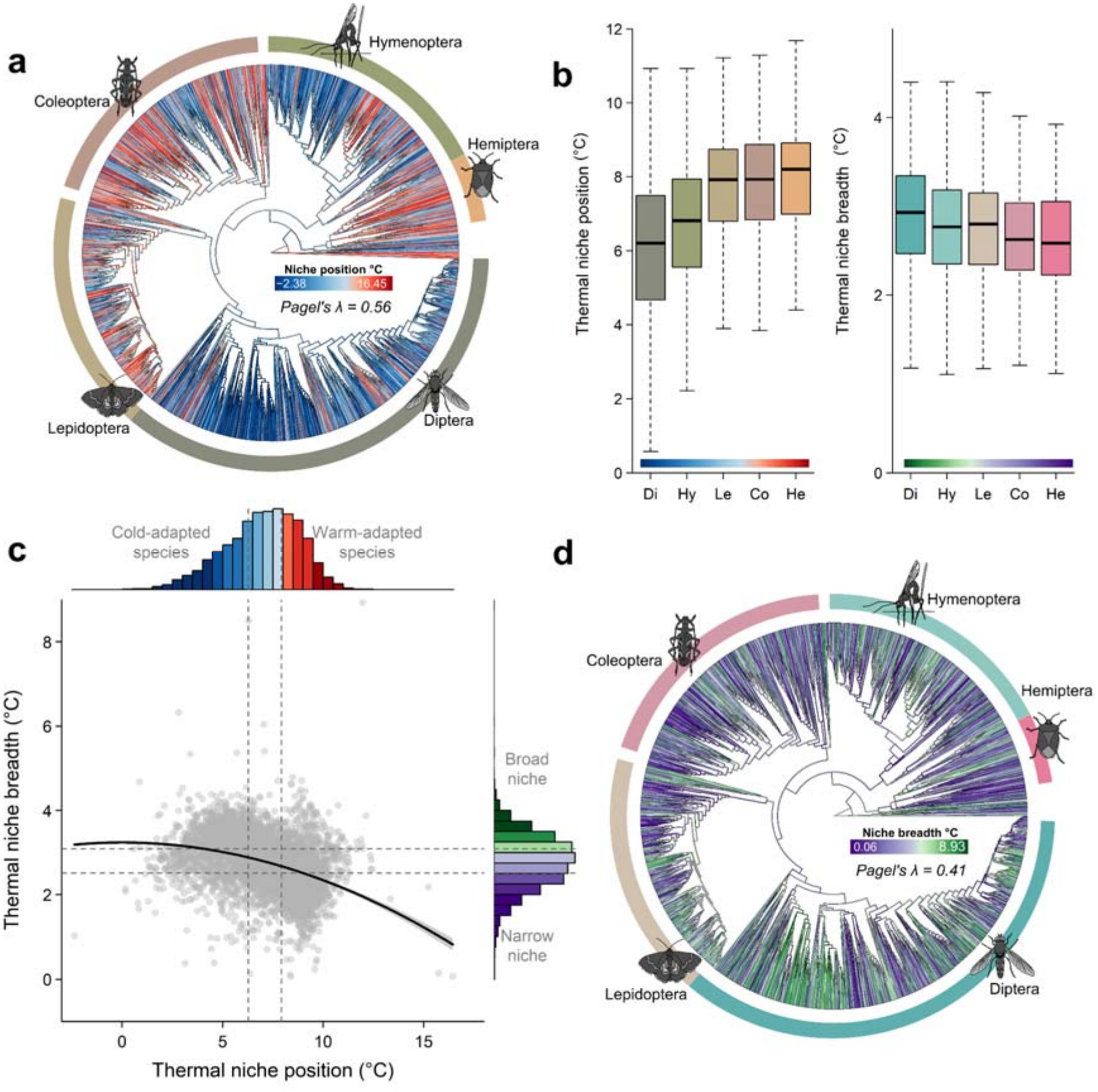
Realized thermal niches across the insect tree of life. Thermal niches at the species level were characterized by niche position and niche breadth, with niche position quantified as the mean temperature across each species’ geographic range (Species Temperature Index, ref.^23^) and niche breadth as the standard deviation of these temperatures. **(a)** Phylogeny coloured by thermal niche position, from cold-adapted (blue) to warm-adapted (red) on a species level (n = 4,918 species). The outer ring highlights the five most species-rich insect orders. (**b)** Distributions of thermal niche position and breadth across the five focal orders. **(c)** Relationship between thermal niche breadth and niche position across species. Vertical dashed lines indicate tertiles of niche position (cold: −2.38–6.28 °C; intermediate: 6.28–7.93 °C; warm: 7.93–16.45 °C), and horizontal dashed lines indicate tertiles of niche breadth (narrow: 0.06–2.51°C; intermediate: 2.51–3.09 °C; broad: 3.09–8.93 °C). Points are individual species; the black line shows a quadratic regression and shading the 95% confidence interval. (**d)** Phylogeny coloured by thermal niche breadth, from narrow (purple) to wide (green) niches on a species level (n = 4,903 species).

Taken together, this non-random phylogenetic structure suggest that occurrence-based niche estimates capture biologically structured variation in thermal physiology across insect lineages.

### Body size reverses the association between coloration and thermal niche position

Across the insect tree of life, body size and colour lightness were largely independent among species (Pearson’s *r* = 0.05, *P* < 0.001; **Extended Data Fig. 1**). Yet, thermal niche position was significantly associated with the interaction between body size and colour lightness (β = 0.26, *P* < 0.001; **Fig. 3, Supplementary Tab. 5**), indicating that the relationship between colour lightness and thermal niche position depends on body size. The predicted relationship reversed at a body size of approximately 5 mm. Above this size, darker taxa were predicted to occupy colder thermal niches, whereas below, darker taxa occupied warmer thermal niches. The apparent interaction was explained by phylogenetic structure (**Supplementary Tab. 6**).

**Figure 3.**
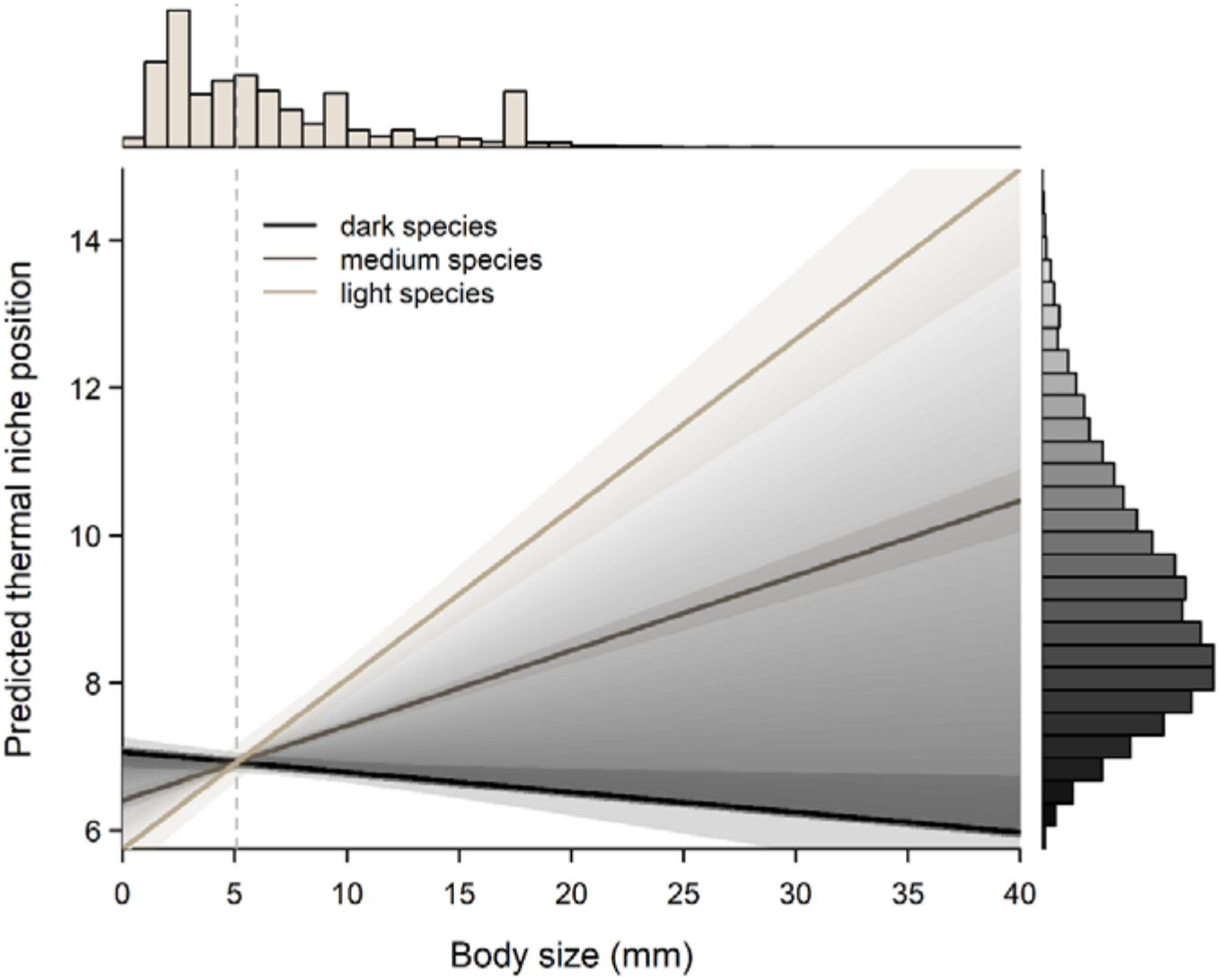
Interactive effects of body size and colour lightness on realized thermal niche position. Predicted thermal niche position from a linear model in response to a body size × colour lightness interaction. Predictions are shown across the gradient from dark (black) to light (beige) species (n = 4,679 species), with shaded areas representing 95% confidence intervals. The grey envelope encompasses predictions across intermediate colour-lightness values, with the median prediction (50% lightness) shown in brown. The vertical dashed line marks the trait-reversal point, where the relationship between body size and thermal niche position changes with colour lightness. Histograms show the distributions of body size (top) and colour lightness (right) raw data. Note that histogram colours (right) represent the calculated colour lightness values across species, while the grey envelope has been lightened to improve the visibility of the prediction lines.

The correspondence of this pattern with theoretical expectations^27^ provides further support for the biological validity of realised thermal niche estimates across the phylogeny and their utility for comparative assessments across spatial and temporal scales.

### Communities thermophilize along broad-scale temperature gradients

Across macroclimatic and seasonal gradients, warmer environments were associated with communities occupying warmer realized thermal niches (**Fig. 4a, b, Supplementary Tab. 2)**, in line with our hypotheses. At the microclimatic scale, however, this relationship was reversed (**Fig. 4c, Supplementary Tab. 2**). Although canopy gaps were generally warmer than adjacent forest sites, community niche position was 0.10 °C lower in gaps than in forests (**Fig. 4c, Supplementary Tab. 2**). In contrast, a decline in elevation corresponding to an equivalent temperature increase as in gaps, led to a 0.16 °C increase in community niche position (**Supplementary Tab. 2)**.

**Figure 4.**
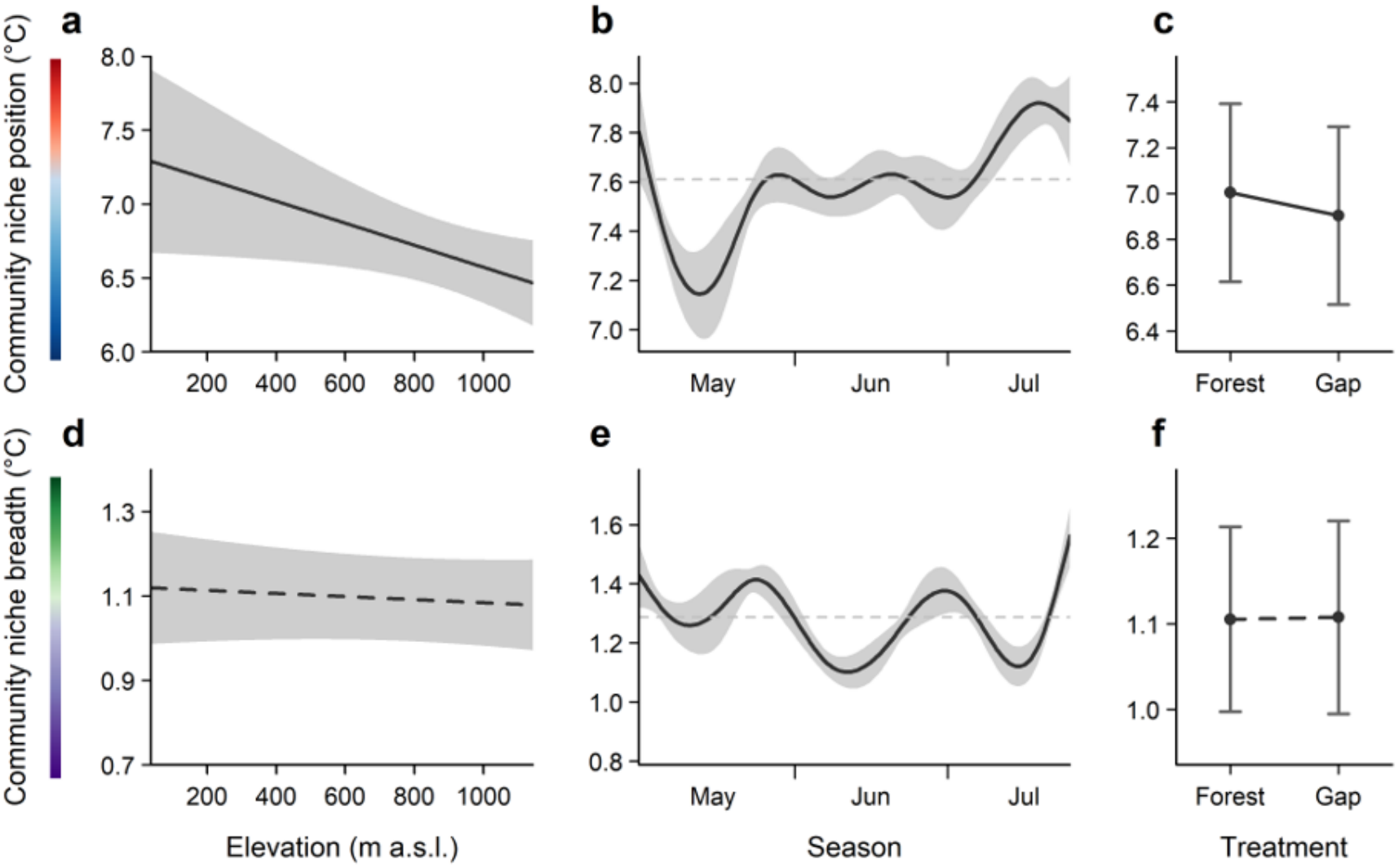
Effects of elevation, season and treatment on community thermal niche position (a–c) and breadth (d–f). Partial effects of elevation on **(a)** community thermal niche position and **(d)** community thermal niche breadth, estimated using a generalized additive mixed-effects model (GAMM). Solid lines indicate significant and dashed and non-significant relationships. Shaded areas represent 95% confidence intervals. Seasonal variation in community niche position **(b)** and niche breadth **(e)**, based on the smooth term for season from the GAMM. Dashed horizontal lines indicate zero change relative to the reference level. **(c, f)** Partial-effects of forest and gap treatments, with error bars indicating 95% confidence intervals. Note that the y-axis scales differ between panels.

The community response along the elevational gradient was driven by the species-specific component, whereas the phylogenetic component remained unaffected by elevation (**Extended Data Fig. 2, Supplementary Table 3; Extended Data Fig. 3, Supplementary Table 4**). The seasonal warming of communities, in contrast, was reflected in increases in both the species-specific and phylogenetic components of community niche position (**Extended Data Fig. 2, Supplementary Table 3; Extended Data Fig. 3, Supplementary Table 4**). Although gap versus forest treatment had no significant effect on either component, both showed a consistent directional shift towards colder niches in gaps (**Extended Data Fig. 2, Supplementary Table 3; Extended Data Fig. 3, Supplementary Table 4**).

Community niche breadth, however, did not vary along the thermal gradients tested (**Fig. 4d–f, Supplementary Table 2**). Similarly, the species-specific component of community niche breadth remained unchanged across thermal gradients. In contrast, the phylogenetic component exhibited a U-shaped seasonal pattern, with the narrowest niches in June, and was broader in gaps than in forest patches (**Extended Data Fig. 2, Supplementary Table 3; Extended Data Fig. 3, Supplementary Table 4**).

### Canopy gaps filter for thermal generalists

Insect biomass was approximately 67% higher in gaps than in forest (**Supplementary Tab. 7**), but the thermal composition of this biomass gain differed among thermal niche categories. In gaps, the biomass of warm-adapted taxa increased 14% less, whereas taxa with intermediate thermal niche positions increased 18% more than the overall biomass response (**Fig. 5a, Supplementary Tab. 8**). Likewise, the biomass of species with broad thermal niches increased 29% more, whereas those with narrow niches increased 26% less than the overall response (**Fig. 5b, Supplementary Tab. 8**).

**Figure 5.**
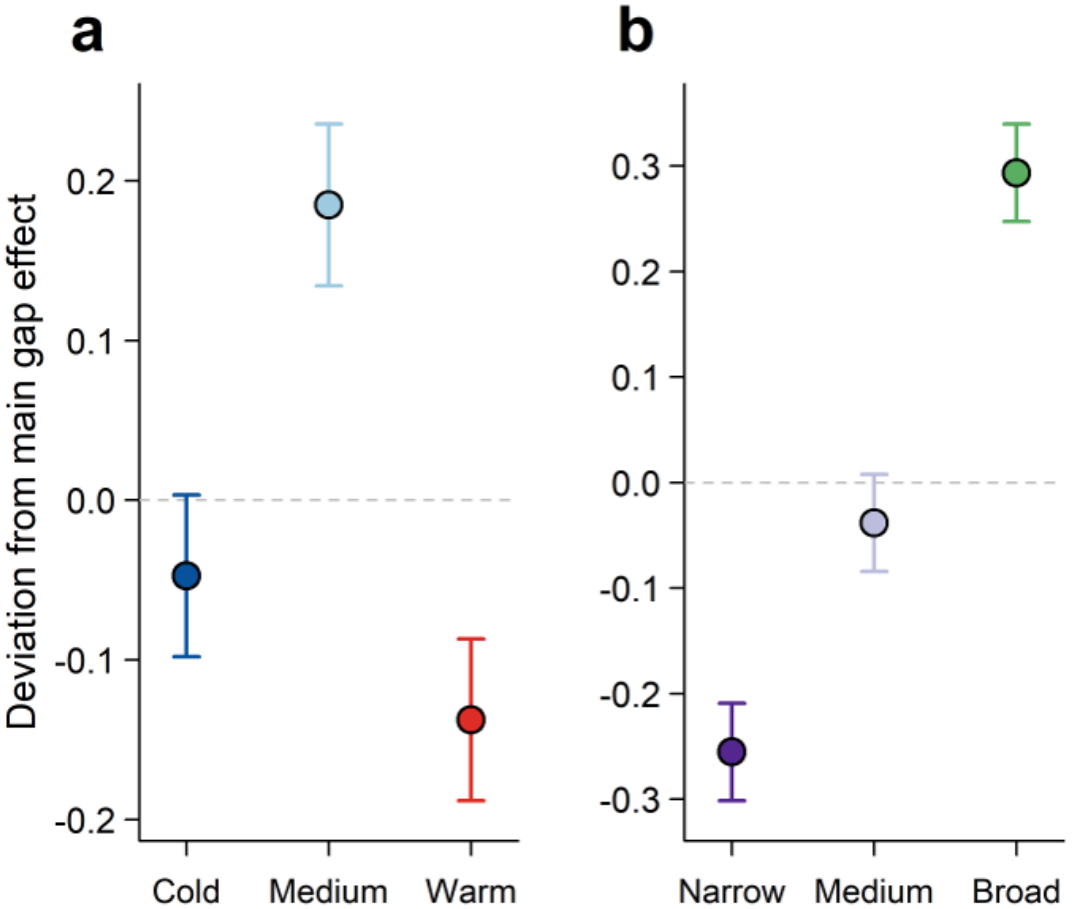
Responses of insect biomass to the canopy gap treatment across niche position and breadth categories. Biomass response ratios for species grouped into tertiles of thermal niche position **(a)** and thermal niche breadth **(b)**. Points show model-estimated gap-to-forest biomass ratios relative to the overall gap effect (dashed line, 0), with error bars indicating 95% confidence intervals. Values above 0 indicate higher biomass in gaps than in forest, whereas values below 0 indicate lower biomass in gaps than in forest.

## Discussion

Our results show that insect community responses to increasing temperatures are not uniform across macroclimatic, microclimatic, and seasonal contexts. Despite the multiple ecological and methodological factors that can obscure distribution-derived thermal niche position to meaningfully reflect species’ thermal affinity^24,25^, particularly within narrow taxonomic subsets^26,28^, our comprehensive sampling across the insect phylogeny showed that it captures the relative thermal positioning across insect lineages well. Realized thermal niche position was positively associated with independently measured heat tolerance across insect families from Afrotropical and Neotropical elevational gradients^3^ (**Supplementary Fig. 3**) and showed similar, albeit weaker, phylogenetic conservatism. This concordance across independent datasets and climatic contexts supports the view that such realized thermal indices capture a substantial physiological component of species’ thermal affinity, supporting their robust application across ecological scales. Consistent with this pattern, ancestral state reconstruction suggests that early insect ancestors occupied warmer thermal niches (**Supplementary Fig. 2**) in line with the warmer climatic conditions prevailing during the geological periods in which these lineages originated and diversified^29^. Our results therefore extend the pattern of insect thermal evolution reported in ref.^3^ from the tropics to temperate regions, and suggest a strongly evolutionary conserved mechanism that even continues to influence present-day species distributions.

Across the insect tree of life, we further found a pronounced size-dependent reversal in the association between pigmentation and thermal niche position, in line with biophysical predictions^27^. While larger bodies have greater thermal inertia and therefore heat and cool more slowly, small-bodied insects more rapidly approach ambient temperature because of their high surface-area-to-volume ratio^30,31^. Since pigmentation further affects solar heat gain, with darker surfaces absorbing more radiation and lighter surfaces reducing solar heating^32^, the thermal consequences of body size should depend on pigmentation. Our results extend previous evidence for lighter coloration in warmer climates, seasons, and elevations for selected taxa as moths, butterflies, or dragonflies^10,22,33^, and for thermal benefits of melanism under cool conditions^10,12^ to large insects more broadly. By contrast, our data showed that smaller-bodied insects were darker at warmer thermal niche positions, potentially because their high surface-area-to-volume ratio allows them to dissipate heat more rapidly, reducing the risk of overheating. Because melanin can enhance desiccation resistance in addition to solar heat absorption^34^ and small bodies might be more vulnerable to desiccation because of their high surface-area-to-volume ratios^35^, darker coloration may be favoured in warm environments where small body size limits overheating. Yet, morphological traits associated with heat gain were largely structured by shared evolutionary history (**Supplementary Tab. 6**), suggesting that differences in thermal affinity reflect coordinated morphological and physiological adaptations that have enabled lineages to occupy distinct thermal environments.

Our approach prioritised phylogenetic coverage across a broad range of insect orders and leveraged metabarcoding to enable species-level identification across diverse insect taxa, allowing us to test the predicted interaction between body size and colour lightness in a single model. Despite biophysical predictions, this interaction has remained difficult to test empirically, because narrower taxonomic datasets often entail strong correlations between body size and pigmentation^12,33^ and species traits are not universally available across the full insect phylogeny. Further, due to the strong phylogenetic signal in thermal tolerance^3^ studies restricted to specific lineages may not capture the full range of thermal adaptations across insects, limiting the extent to which their findings can be generalized to the entire insect tree of life. Using a deliberately coarse but phylogenetically consistent approach based on image snippets of insect specimens, we could quantify colour lightness for 95% of the species in our dataset. Further, estimating body size from congeneric or closely related taxa enabled us to examine the predicted trait associations across a broad range of insect lineages. With results largely in line with predictions^27^, these results further underline the biological validity of thermal niches derived from occurrence records. Nevertheless, because phylogenetically imputed trait estimates cannot disentangle the contributions of shared ancestry and independent evolutionary adaptation to the observed relationships, comparative morphological measurements of body size and colour lightness across a broader range of taxa, including poorly studied groups, remain essential.

We acknowledge the coarse resolution of our color and body size data. Ideally, trait data should be derived from precise, standardized measurements using consistent protocols and image sources^36,37^. Such approaches provide more accurate trait estimates, but comprehensive datasets of this kind are not yet available across insect orders. Given that our coarse morphological traits were used primarily to assess the validity of our thermal niche estimates, rather than as focal variables in our analyses, and that our results are consistent with theoretical expectations, we consider this approach appropriate for capturing broad patterns across the insect tree of life. We further want so stress that species identification based on metabarcoding depends on the completeness and accuracy of reference libraries^38^, while species occurrence records are subject to sampling biases and uneven spatial coverage^25^. Yet, robustness analyses showed that phylogenetic structuring of thermal niche position and breadth (**Supplementary Tab. 10, Supplementary Tab. 11**), their negative relationship (**Supplementary Tab. 9**), and the community thermal niche responses across scales (**Supplementary Fig. 4, Supplementary Fig. 5**) remained largely unchanged when species with limited spatial coverage were progressively excluded. Notably, these patterns remained robust even when fewer than half of the species in the original dataset were retained.

These validated species-level estimates of thermal affinity shaped the thermal composition of insect communities. Across macroclimatic and seasonal temperature gradients, communities shifted towards species with warmer realized thermal niches, largely consistent with previous findings for selected insect taxa^3,9,10,12^. Whereas elevational cooling of communities was driven primarily by species-specific thermal filtering i.e., the replacement of warm-niche species with cold-niche species, seasonal shifts in community thermal niche position reflected both turnover among evolutionary lineages and species replacement within lineages (**Extended Data Figs. 2, 3)** suggesting that spatial and temporal thermal gradients structure insect communities through different assembly processes. In line, closely related species of rolled-leaf beetles occupied different elevational zones on tropical mountains in Costa Rica^39^, indicating that thermal adaptation is not solely constrained by shared ancestry. Together, these findings also highlight that the ecological consequences of warming depend not only on its magnitude but also on its temporal context. They underscore the importance of considering insect activity periods when assessing climate-change impacts on temperate insect communities^40^, as climatic extremes like heat waves may have different ecological effects depending on when they occur relative to the seasonal thermal niche of the community^41^. Community niche breadth, in contrast, was largely invariant across the thermal gradients tested, but was higher in gaps when species occupying few grid cells were excluded (**Supplementary Fig. 5**) and for the phylogenetic component (**Extended Data Fig. 2, Supplementary Tab. 3**). The increase in thermal niche breadth in gaps is consistent with the latitude-niche breadth hypothesis and its altitudinal extension^42^, which predict broader niches under greater environmental variability, potentially reflecting the need to tolerate a wider range of environmental conditions. A similar seasonal pattern as in the phylogenetic component of community niche breadth has also been reported in mosquito communities^43^, suggesting that seasonal turnover may constrain the range of thermal affinities represented during the warmest part of the year.

At the microclimatic scale, however, insect communities did not thermophilize. Instead, communities in warmer canopy gaps had lower community niche positions and were disproportionately composed of species with broader thermal niches. This contrasting response underscores that macroecological predictions do not necessarily translate to finer spatial scales. In contrast to the local thermophilization of sessile plants in forest gaps^17,18^, mobile taxa such as insects can avoid unfavourable thermal conditions through behavioural thermoregulation^44^. This might be particularly relevant in our experimental setup, where gaps were relatively small (30 m in diameter) and located adjacent to buffered closed forest stands.

Diel variation in microclimate may further contribute to these contrasting community responses. Although forest gaps are warmer on average (**Supplementary Fig. 1**), this average conceals strong diel variation with higher temperatures during the day, but cooler conditions at night than the closed forest^15^. Such diel temperature differences may have important ecological consequences. For example, higher nighttime surface temperatures have been shown to enhance deadwood decomposition rates in forests^45^. However, because our Malaise traps integrate insect activity over the entire 24-hour cycle, we cannot link species occurrences to specific times of day. Yet, most insect activity globally occurs at night^46^, and 24-h time-resolved Malaise trap catches in boreal forests suggest highest insect activity from late afternoon until the morning hours^47^. Interestingly, a recent study at some of our study sites showed that gaps are already becoming cooler than closed forests at around this time of the day^14^. Consequently, periods of high insect activity may overlap with periods when gaps are cooler than closed forests, potentially reducing the biomass contribution of warm-adapted species in gap samples (**Fig. 5a**). This interpretation is consistent with recent evidence that nighttime temperatures shape forest insect communities in our experiment^48^, potentially by exerting contrasting effects on the abundance of different insect groups^49^.

Further, canopy opening increases the spatial heterogeneity of thermal microsites^14^, which in turn may favour species with broader individual thermal niches that can exploit a wider range of local thermal conditions (**Fig. 5b**). Given the negative relationship between thermal niche breadth and position at the species level (**Fig. 2c**), this filtering may contribute to insect community cooling in canopy gaps. A similar shift towards colder, thermal generalist-dominated insect communities under daytime sampling in intensively managed grasslands^50^, where mowing similarly reduces vegetation buffering^51,52^, supports this interpretation.

Yet, canopy opening alters temperature alongside other habitat conditions. Canopy gaps increase light availability and thereby promote understory vegetation^53^, potentially increasing resource availability for pollinating insects, many of which belong to relatively cold-adapted lineages of Hymenoptera and Diptera. Canopy opening also increases rainfall and soil moisture on site^53^. Because thermal and moisture requirements may be functionally coupled^54^, these changes in humidity could indirectly contribute to shifts in community thermal niches. In line, peatlands in the temperate zone often harbour boreal and boreo-montane insect taxa whose persistence has been associated with the distinctive hydrological, edaphic, and microclimatic conditions that may provide local refugia for such cold-adapted species^55^. Nevertheless, the unexpected shift towards lower community thermal niche positions under open canopies, highlights the need to further elucidate the mechanisms underlying thermal community assembly at fine spatial scales by incorporating additional ecological trait gradients, such as species mobility or diel activity. Understanding these mechanisms may improve our ability to anticipate insect community responses to global climate warming and identify local management measures that could partly mitigate its effects.

Together, our results demonstrate that insect-community thermal responses are scale-dependent and bear a strong imprint of evolutionary history. While deeply phylogenetically rooted patterns of thermal affinity continue to shape current species distributions and help explain community thermal composition, responses at fine spatial scales did not align with expectations based on macroclimate. Accounting for the fine-scale thermal environments experienced by organisms at the time of sampling may therefore be essential for predicting biodiversity responses to climate change, particularly in ecosystems where climatic warming coincides with climate-driven habitat modification.

## Online Methods

### Study design

This study was conducted as part of a large-scale forest manipulation experiment investigating the effects of increased forest structural heterogeneity on biodiversity and ecosystem functioning (BETA-FOR)^56^. Experimental sites were distributed across beech-dominated temperate broadleaf forests in Germany, spanning 38–1,144 m above sea level. Sites were located in the Bavarian Forest National Park (B04, B05, B06, B07), the University Forest of Julius-Maximilians-Universität Würzburg (U01, U02, U03), the Hunsrück-Hochwald National Park (H09), and the districts of Passau (P08), Saarland (S10) and Lübeck (L11; **Fig. 1**). At each site, a set of experimental patches measuring 50 m × 50 m was established. In the University Forest each site contained 30 patches, whereas sites in all other regions contained 18 patches each. In total, this resulted in 234 patches. In 106 of these patches canopy structure was experimentally manipulated through silvicultural interventions, while the remaining 128 patches served as untreated closed canopy controls (see ref.^56^ for details). The interventions were performed in the winters of 2015/16 (Bavarian Forest, Passau), 2016/17 (Saarland, Lübeck, Hunsrück) and 2018/19 (University Forest) and comprised two treatment categories: gap cutting of trees in the patch centre and selective cutting of individual trees distributed across the patch. Gap cutting created canopy openings of approximately 30 m in diameter (n = 53 patches), whilst selective cutting largely maintained closed-canopy conditions (n = 53 patches). Terrestrial laser scanning revealed no differences in canopy openness between patches subjected to selective cutting and untreated controls one year after the intervention, reflecting rapid crown expansion of the remaining trees in the selectively cut patches^57^. We therefore pooled selective cutting and control patches into a single non-gap category for subsequent analyses.

### Insect sampling

For insect diversity assessment we deployed one Malaise trap (Townes type with black roof; dimensions: height front: 0.90 m; height rear: 0.60 m; length: 1.60 m) in the central area of each experimental patch. Traps were operated continuously from May to July. Due to logistical constraints, sampling was split across two years: sites U01, U02, U03, B04, B05, B06, B07, and P08 were sampled in 2022, while sites H09, S10, and L11 were sampled in 2023. As part of the long-term monitoring of the project, sites U02, B06, and P08 were re-sampled in 2023. To increase sample size, we included all samples from this re-sampling that had been processed by the time of this analysis. Collection bottles of the Malaise traps were equipped with 70% ethanol as a preservative solution. Samples were collected fortnightly, resulting in six sampling periods per patch (n = 1726 samples; 234 patches across all sites × 6 sampling events + samples from re-sampling). Samples were sieved (8 mm mesh), thereby separating specimens into a small and large fraction. Each fraction was weighed separately. For species identification using COI-5P (mitochondrial cytochrome c oxidase subunit I) metabarcoding, sample fractions were dried, ground and pooled at a 9:1 ratio (for details on the metabarcoding process see ref.^19^).

### Environmental data

Air temperature was measured in the centre of each patch at 2 m height using a Easylog EL-USB-2 temperature logger (Lascar Electronics, Salisbury, UK), installed under a radiation shield (TX Cover; Technoline, Bernburg, Germany) to avoid direct solar heating and associated measurement bias. Due to logistical constraints in logger installation, measurements of on-site air temperature for 2022 were only available for sites U01, U02, U03, whereas for 2023 it was available for all forest sites of the project. Temperature was recorded at 30-minute intervals throughout the sampling period. Occasional data gaps due to logger malfunction or temporary data loss were identified and reconstructed using imputation based on neighbouring loggers via the R package mtsdi^58^ ensuring continuous time series for subsequent analyses. We used the available temperature data from 2022 and 2023, restricted the dataset from May to July and calculated daily mean air temperature per patch.

To depict the general relationships between mean air temperature and temperature range across the thermal gradients in our study system we fitted generalized additive models using the *gam* function from the mgcv package^59^. We included elevation and treatment as parametric predictors, and day of year as a smooth term to capture nonlinear seasonal variation. Patch, site, and year were included as random effects. Mean air temperatures decreased with elevation, increased as the season progressed and were higher in gaps than forest (**Supplementary Fig. 1a-c)**. The magnitude of this temperature increase in gaps was approximately equivalent to the temperature difference associated with a 221-m decrease in elevation (**Supplementary Tab. 1**). Temperature range was higher at low elevations and in gaps but did not display a clear seasonal pattern within our sampling interval from May to July (**Supplementary Fig. 1d-f)**. Yet, because precise temperature measurements were not available for all exact insect-sampling intervals, we refrained using measured temperature data, but stuck to elevation, season and treatment (gap vs. forest) as proxies for the identified thermal gradients in subsequent analyses of insect communities.

### Insect data processing

Insect data processing followed previously established workflows^19,60^ and was conducted in R version 4.4.3^61^. We first constructed an insect sample-by-OTU (operational taxonomic unit) read matrix by excluding all non-insect taxa as well as unassigned OTUs at the family level. To correct for an inflated number of singletons (i.e., single reads) in metabarcoding data, we estimated the number of true singletons by applying an extended approach of ref.^62^. This approach infers the expected number of true singletons based on the relationship between singleton frequencies and the observed frequencies of doubletons, tripletons, and quadrupletons. Surplus singletons were randomly removed from the dataset.

### Phylogeny

We reconstructed a phylogeny for all OTUs in the metabarcoding data based on their DNA sequence and a backbone tree^60^. For this, we sourced an insect phylogeny with tips at the family level^63^. For each family, a separate subtree was calculated, using the *AlignSeqs* function from DECIPHER^64^ and a maximum likelihood model implemented in the *TreeLine* function. Next, all subtrees were grafted into the backbone tree using the *bind.tree* function from the ape package^65^. Branch lengths were calibrated with the *bladj* algorithm from phylocomr^66^, which estimates node ages based on fossil calibration points sourced from ref.^63^ while unknown ages are evenly distributed between known nodes. Terminal tip heights were equalized with the *forceEqualTipHeights* function from ips^67^. Note that while this gives the appearance of an ultrametric tree, the branch lengths do not represent absolute time, but the result is a phylogeny with relative branch lengths. Because individual species could be represented by multiple OTUs, we pruned the phylogeny to the species level by removing OTUs without a species assignment and retained a single OTU per species.

### Thermal niche metrics across species

To assess variation in insect thermal niches, we assessed thermal niche position and thermal niche breadth per species. Thermal niche position was quantified using the Species Temperature Index (STI), defined as the long term mean annual temperature across the geographic distribution of a species^23^ and thermal niche breadth was calculated as the standard deviation of all temperature values per species^68^. To obtain geographic distribution data, we compiled occurrence records for all species in our Malaise trap dataset. Records were retrieved from the Global Biodiversity Information Facility (GBIF). In the first step, we extracted species names from the metabarcoding dataset and validated them against the GBIF Backbone Taxonomy using the *name_backbone* function from the rgbif package^69^. We retained species with exact matches and accepted species name and downloaded their occurrence records using the *occ_download* function based on accepted GBIF taxon keys. Records were filtered to retain only those with geographic coordinates *(hasCoordinate = TRUE)* and without reported geospatial issues *(hasGeospatialIssue= FALSE)*, resulting in a dataset of 93,218,358 occurrence records representing 4,943 species^70^.

For STI calculation, we followed ref.^71^. We restricted GBIF records to Europe, which narrowed our dataset to 4,918 species, and aggregated the occurrences to the Common European Chorological Grid Reference System (CGRS). We extracted the mean annual temperature (BIO1; 1970–2000) at 2.5 arc-minute resolution from WorldClim2^72^ and matched it to the same grid. We then calculated thermal niche position (mean) and thermal niche breadth (standard deviation) of these grid-cell temperatures. For 15 species, no estimate of niche breadth could be obtained, because these species were recorded in only a single grid cell. We pruned the phylogeny accordingly (niche position = 4918 species, niche breadth = 4903 species) and quantified the phylogenetic signal in thermal niche metrics using Pagel’s λ^73^ as implemented in the *phylosig* function from phytools^74^ for both thermal niche position and thermal niche breadth.

Because thermal traits were assessed based on occurrence records, which are subject to geographic and detectability biases, we assessed the robustness of thermal traits across a series of occurrence thresholds. We progressively excluded species occurring in less than 10 to 250 grid cells from species level thermal trait analysis in intervals of 10. The maximum threshold of 250 grid cells was selected based on ref.^75^, which identified this level as sufficiently robust for the estimation of distribution-derived thermal traits.

### Thermal community metrics

Based on species-level thermal traits, we characterized the thermal niche structure of local communities. For this we aggregated the insect sample-by-OTU matrix to species level by summing read counts of different OTUs that belong to the same species. For each sample, we then quantified community thermal niche position as the community-weighted mean (CWM) of species’ thermal niche positions. Because metabarcoding does not provide reliable abundance estimates, CWM values were weighted by the biomass contribution of each species. Given the positive correlation between specimen biomass and metabarcoding read frequency^76^ we estimated relative species biomass from metabarcoding read proportions within the respective large (≥8 mm) or small (<8 mm) size fraction, weighted separately, to which species were assigned based on body size. Community thermal niche breadth was estimated as the standard deviation across all thermal niche positions of the species in that sample, with species again weighted by their relative biomass.

To better understand community thermal niche responses, we decomposed the thermal niche position of each species into its phylogenetic and species-specific trait component following ref.^33^. The phylogenetic component represents the part of trait variation explained by phylogenetic structure, as captured by significant axes of a phylogenetic principal coordinates analysis (PCoA) based on patristic distances among species, while the species-specific component corresponds to the residual variation in niche position not explained by the selected phylogenetic axes.

We identified significant phylogenetic axes by correlating niche position with each respective PCoA axis. We obtained the phylogenetic components from the fitted values and the species-specific components of the residuals, of a linear model relating niche position to the significant phylogenetic PCoA axes. We quantified community thermal niche position for both the phylogenetic and species-specific components as the biomass-weighted CWMs of the respective species’ traits, and community niche breadth as the biomass-weighted standard deviation of the respective phylogenetic and species-specific components.

### Insect morphological traits

For our sampled insects we compiled data on body size and colour lightness. Body size data were obtained from ref.^77^ complemented by refs.^78–80^. For species lacking species-specific measurements, values were estimated based on phylogenetic relationships, an approach supported by the strong phylogenetic conservatism of body size^37^. To measure colour lightness, we sourced photographs for taxa included in the thermal niche analyses. Images were sourced from the original resources referenced in GBIF. We retrieved image URLs from GBIF occurrence records using the *occ_search* function of the rgbif package^69^ and automatically downloaded up to 100 random images per species using the *download.file* function. We then manually screened the images to retain a single valuable representative image of the species’ imago, excluding images with obvious reflections, colour biases or larvae. We displayed each image and extracted a characteristic rectangular snippet of the insect body-region resembling the predominant body colouration and pattern using Windows Snipping Tool. We imported the image snippet files into R, converted them in grayscale and quantified species-specific colour lightness as the mean grayscale intensity across all pixels. Because photographs were unavailable for some species, complete colour lightness and body size estimates could be retained for 4,679 out of 4,918 species (∼95%).

Our approach prioritized phylogenetic coverage, enabling estimation of colour lightness across the entire insect phylogeny using a deliberately coarse but phylogenetically consistent protocol. Although standardized images are available for few taxa, substituting our estimates with these data would have introduced phylogenetically structured differences in image acquisition and thus confounded biological signal with methodological bias. To assess the robustness of our coarse-grained estimates, we correlated them with colour lightness values obtained from standardized photographs of Lepidoptera^79^, a group for which such standardized image data are exceptionally well developed. Across 277 shared lepidopteran species, the two measures were positively correlated (Pearson’s *r* = 0.48, *P* < 0.001) supporting the use of our estimates.

Nevertheless, our trait data remain relatively coarse, reflecting limited availability of standardized images and missing body-size information for some taxa. However, because these traits served as independent biological correlates of distribution-derived thermal affinities rather than as direct hypothesis tests, their consistency with theoretical predictions and previous studies supports their use. This approach also retains the broad phylogenetic coverage needed for comparative analyses across insects. However, standardized trait-measurement protocols, such as those for colour lightness^36^, and their application at scale remain essential for direct investigations of insect thermoregulatory traits across a larger range of taxa.

### Statistical analysis

Statistical analysis was performed in R version 4.4.3^61^. First, we examined the relationship between species-level thermal niche position and thermal niche breadth using a quadratic linear model. First, we examined the relationship between species-level thermal niche position and thermal niche breadth using a quadratic linear model. Based on previous evidence that species occurring at the extremes of environmental gradients have narrower niches than species at intermediate positions^81^, we hypothesized a unimodal relationship, with thermal niche breadth peaking at intermediate thermal niche positions.

To quantify responses of community thermal niche structure to canopy treatment, elevation, and season, models (GAMMs) using the *gam* function in the mgcv package^59^, assuming a Gaussian error distribution with an identity link. We modelled the response of biomass-weighted community thermal niche position and breadth as a function of canopy treatment and elevation and included the mean day of a trap-specific sampling period by a smoothed nonlinear spline of time to account for seasonality. We further added patch identity, site, and year as random effects (bs =”re”) to account for the nested experimental design and inter-annual differences. We repeated this analysis with the phylogenetic and the specific component of the community thermal niche.

To investigate variation in community thermal structure, species were assigned to tertiles of thermal niche position (cold, intermediate and warm) and thermal niche breadth (narrow, intermediate and broad), based on their respective estimated thermal niche metrics. For each niche metric, we fitted generalized additive mixed models (GAMMs) with a Gaussian error distribution and an identity link function using the *bam* function from the mgcv package^59^. Biomass values were log-transformed as log(x + 1) prior to modelling to reduce skewness and improve model fit. Biomass within each niche category was modelled as a function of elevation, niche category, canopy treatment, and their interaction. Niche category was included as a fixed effect to account for baseline differences in biomass among categories, whereas the treatment × niche-category interaction tested whether biomass responses to canopy manipulation differed among niche categories, thereby assessing whether canopy treatment altered the thermal composition of the community. To account for seasonal differences in biomass, we included the mean day of a trap-specific sampling period as a smooth term, as well as sample, patch, site, and year as random effects. The results remained highly robust when accounting for potential biases in GBIF data by excluding species recorded in a limited number (1-250) of grid cells (**Supplementary Tabs. 10-12**).

Following model fitting, we used estimated marginal means implemented in the emmeans package^82^ to quantify the overall and category-specific effects of canopy treatment. The overall gap effect was estimated by contrasting gap and non-gap conditions, with equal weighting across the three thermal affinity and breadth categories. We then estimated gap-to-non-gap biomass ratios separately for each category using conditional estimated marginal means. To assess whether treatment responses differed among categories, we compared the category-specific gap-to-non-gap contrasts using pairwise contrasts, with p-values adjusted for multiple comparisons using the Holm method. All estimates were back-transformed to the response scale (type = “response”) and are reported as biomass ratios (gap/non-gap).

To identify morphological traits associated with thermal niche position at the species level, we tested the effects of body size and colour lightness on species’ mean thermal niche position using a linear model with the *lm* function. The model included body size, colour lightness and their interaction as fixed effects. To account for shared evolutionary history among species, we subsequently fitted a phylogenetic generalized least-squares (PGLS) model using the *pgls* function in the caper package^83^. The phylogenetic covariance structure was based on the species-level phylogeny, and Pagel’s λ was estimated by maximum likelihood (λ = “ML”). The PGLS model included the same predictors and body size × colour lightness interaction term as the non-phylogenetic linear model.

## Acknowledgement

We thank the BETA-FOR team, the interns of the Bavarian Forest National Park, the students of the summer forest ecology course 2026 and all other assistants for support in sample processing. J.R., J.M., C.W., O.M., N.E., M.S.-L., F.v.d.P. and K.P. received funding from the German Research Foundation (DFG) within the research unit ‘BETA-FOR’ (project no.: 459717468). J.R. acknowledges additional funding from the Bavarian State Ministry for Food, Agriculture, Forestry and Tourism (grant no.: L062). N.E. acknowledges support from the German Centre for Integrative Biodiversity Research Halle–Jena–Leipzig, funded by the German Research Foundation (DFG; FZT 118, 202548816), as well as from the DFG (Ei 862/29-1).

## Author contributions

J.R. conceived the study idea through discussions with K.P. J.R. and J.M. designed the study. J.R., C.W., O.M., K.P. and O.D. collected the data. J.R. performed statistical analyses with advice from J.M., O.M. and M.W.C. J.R. generated the figures and wrote the first draft of the manuscript. J.M., O.M., O.D., K.P., C.W., F.v.d.P., N.E., M.S.-L., A.S.M, D.S., C.A., M.W.C. and B.S. provided comments on the manuscript. All authors critically revised the manuscript and agreed on its publication.

## Extended Data Figures

**Extended Data Fig. 1.**
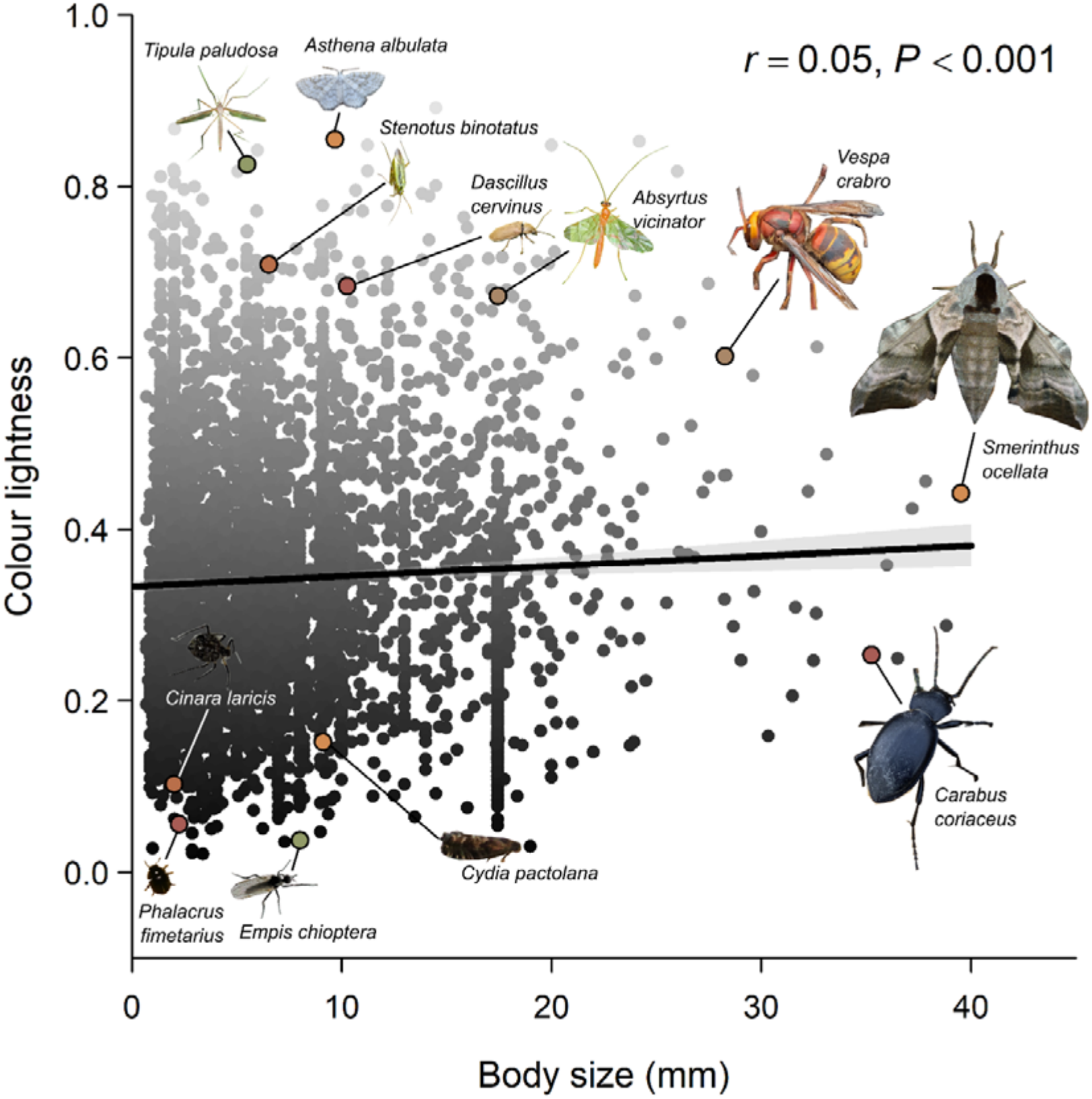
Relationship between body size and colour lightness across species. Scatter plot showing colour lightness as a function of body size (mm). Each grey point represents a species; selected taxa are exemplarily highlighted and illustrated, with point colours indicating taxonomic order (green, Diptera; red, Coleoptera; brown, Hymenoptera; orange, Heteroptera; yellow, Lepidoptera). The black line indicates the fitted linear relationship. Pearson’s correlation coefficient and associated *P* value are shown in the upper right. The relationship is statistically significant but very weak (*r* = 0.05, *P* < 0.001). Image sources of insect images are provided in the Supplementary Information.

**Extended Data Fig. 2.**
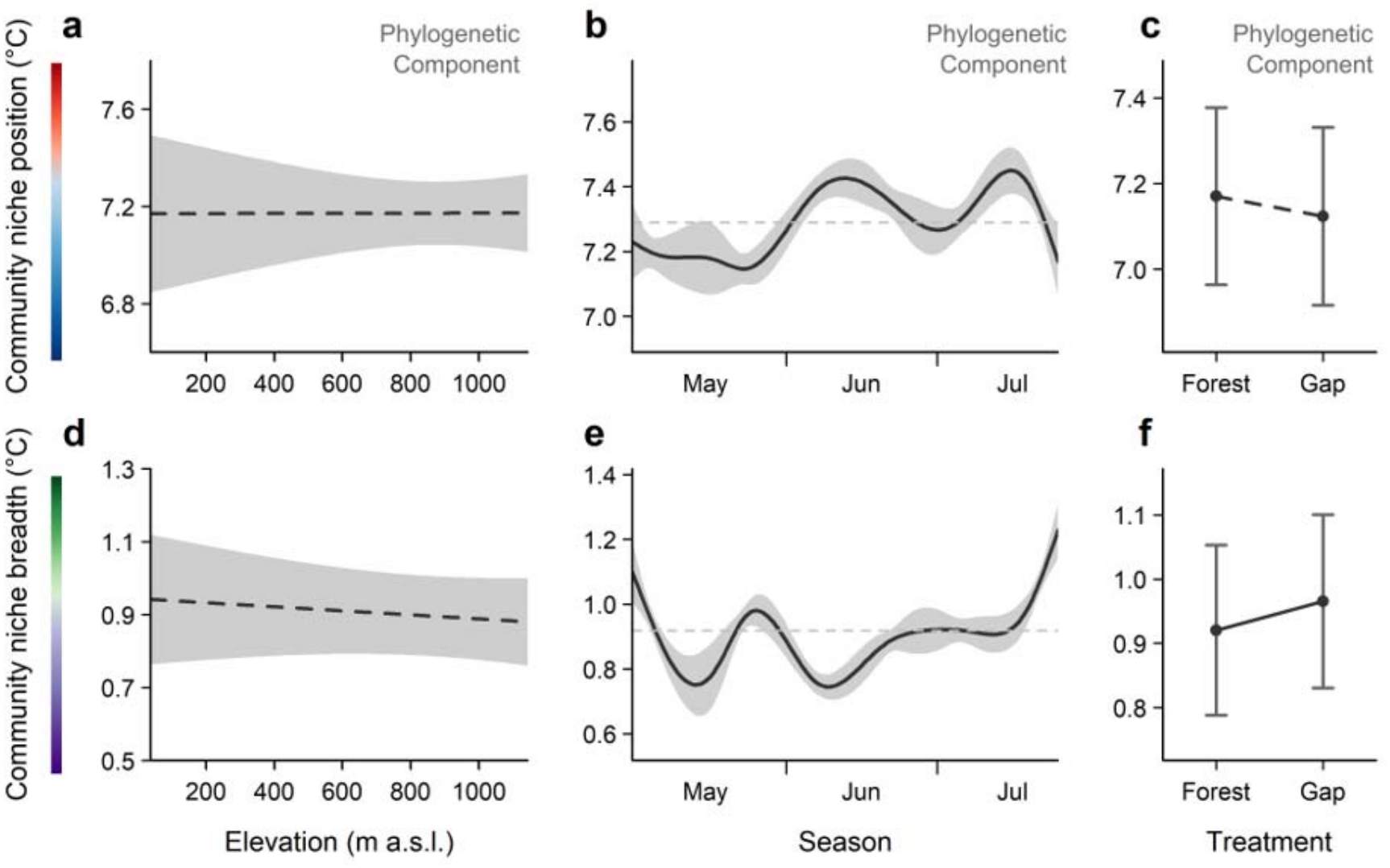
Effects of elevation, season and canopy treatment on the phylogenetic component of community thermal niche position (a–c) and breadth (d–f). (a, d) Partial effects of elevation on the phylogenetic component of community niche position and niche breadth, respectively; solid and dashed lines represent fitted relationships, with shaded areas indicating 95% confidence intervals. (b, e) Seasonal variation in the phylogenetic component of community niche position and niche breadth, respectively, based on the smooth term for season from the GAM, with shaded areas indicating 95% confidence intervals. Dashed horizontal lines indicate zero change relative to the reference level. (c, f) Partial-effect plots for forest and gap treatments, with error bars indicating 95% confidence intervals.

**Extended Data Fig. 3.**
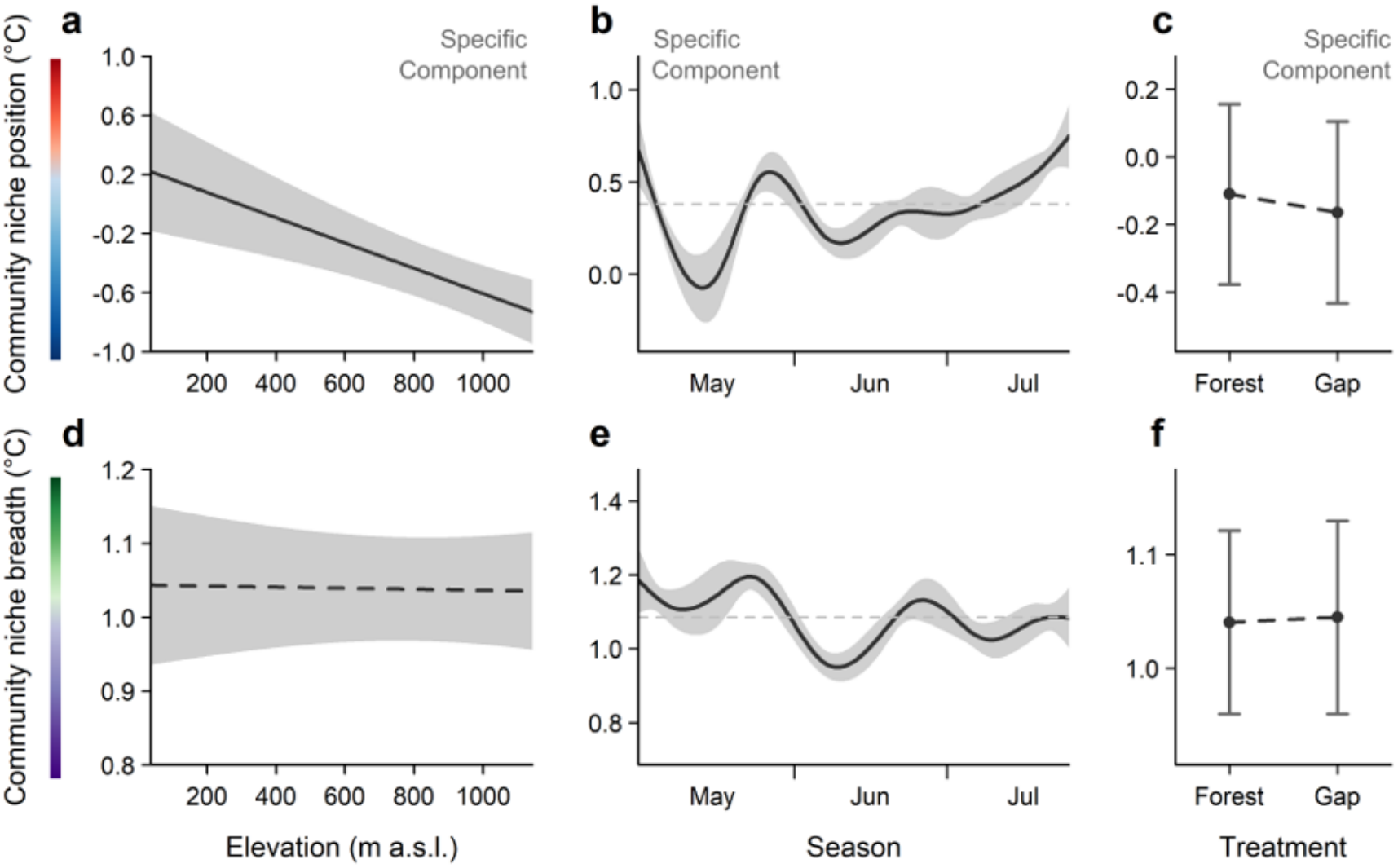
Effects of elevation, season and canopy treatment on the specific component of community thermal niche position (a–c) and niche breadth (d–f). (a, d) Partial effects of elevation on the specific component of community niche position and niche breadth, respectively; solid and dashed lines represent fitted relationships, with shaded areas indicating 95% confidence intervals. (b, e) Seasonal variation in the specific component of community niche position and niche breadth, respectively, based on the smooth term for season from the GAM, with shaded areas indicating 95% confidence intervals. Dashed horizontal lines indicate zero change relative to the reference level. (c, f) Partial-effect plots for forest and gap treatments, with error bars indicating 95% confidence intervals.

