## Supplementary Information for "Macroclimate and microclimate drive contrasting thermal niche responses in insects"

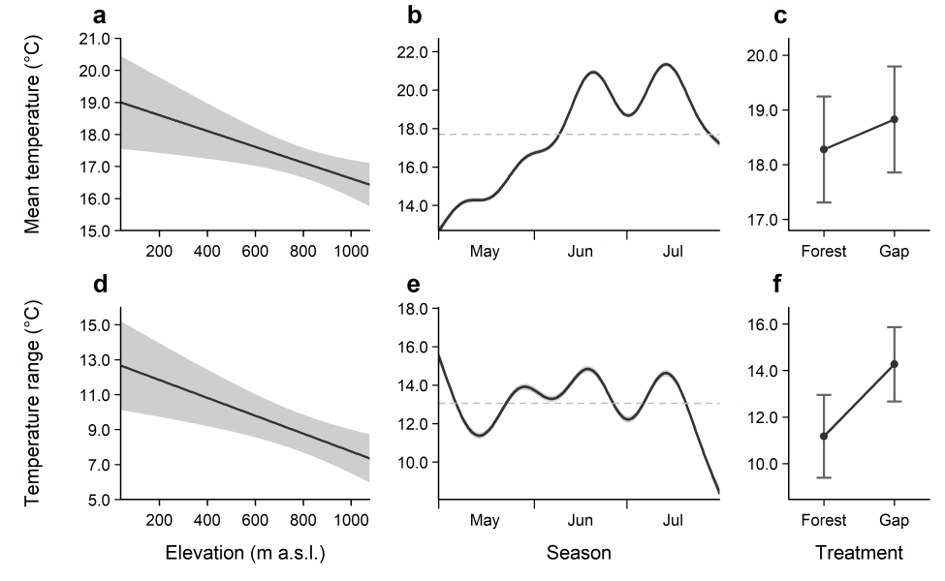

**Supplementary Figure 1. Mean air temperature and temperature range across elevation, season, and canopy treatment.** Air temperatures were recorded at a height of 2 m in the centre of each patch in 2022 (University Forest) and 2023 (all sites) and aggregated to daily means and daily temperature range per patch. Analyses were restricted to the period from May to July. Temperature variables were modelled using generalized additive mixed models (GAMMs) with elevation, season (i.e., smooth term for day of year), and canopy treatment as explanatory variables, and year, patch, and site as random effects. Mean air temperatures **(a)** and temperature ranges **(d)** decreased with increasing elevation. Mean air temperature increased as the season progressed **(b**), while temperature range showed no clear seasonal trend **(e)**. Yet, both temperature facets were higher in gaps than in forest **(c, f)**.

**Supplementary Table 1.** **GAMM analysis of average daily temperature and temperature range in relation to canopy treatment, elevation and sampling period.** Generalized additive mixed models (GAMMs) based on 184 sampling days testing the effects of canopy treatment (gap versus non-gap), elevation and sampling period, represented by the mean day of year of each sampling period, on the 24-hour daily mean temperature and the temperature range. Patch, region and year were included as random effects to account for the experimental design and repeated sampling within patches. Significant results are shown in bold.

|  |  | **Estimate** | **Std. Error** | **t value** | **Pr(>\|t\|)** |
| --- | --- | --- | --- | --- | --- |
| Average temperature | (Intercept) | 17.69 | 0.72 | 24.46 | <0.001 |
|  | **Gap vs. Non-gap** | **0.55** | **0.08** | **6.87** | **<0.001** |
|  | **Elevation** | **-2.47e-03** | **9.11e-04** | **-2.71** | **0.01** |
|  | **s(season)** |  |  | **1542.56** | **<0.001** |
|  | **s(patch)** |  |  | **2.68** | **<0.001** |
|  | **s(region)** |  |  | **544.88** | **<0.001** |
|  | **s(year)** |  |  | **9591.45** | **<0.001** |
| Temperature range | (Intercept) | 13.05 | 1.16 | 11.29 | <0.001 |
|  | **Gap vs. Non-gap** | **3.10** | **0.41** | **7.56** | **<0.001** |
|  | **Elevation** | **-0.01** | **1.55e-03** | **-3.30** | **<0.001** |
|  | **s(season)** |  |  | **255.62** | **<0.001** |
|  | s(patch) |  |  | 162.39 | 0.16 |
|  | **s(region)** |  |  | **10321.79** | **<0.001** |
|  | **s(year)** |  |  | **13556.63** | **<0.001** |

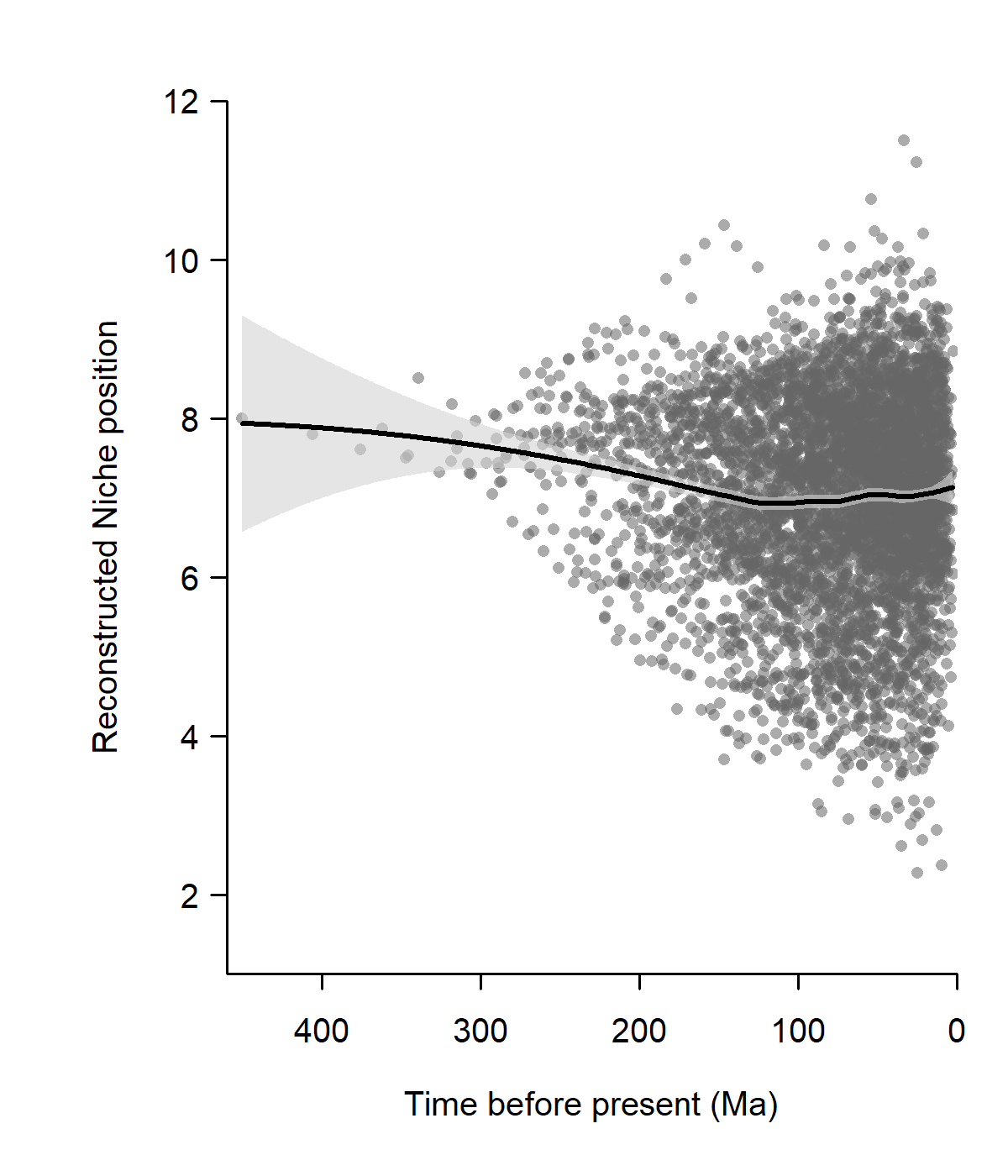

**Supplementary Figure 2. Reconstructed thermal niche position of insect ancestors across geological time.** Data points represent reconstructed ancestral trait values based on the thermal niche position (STI) of 4,918 extant insect species mapped onto the phylogeny. The LOESS curve illustrates the smoothed relationship between reconstructed thermal niche position and geological time (Ma), with the shaded area indicating the 95% confidence interval.

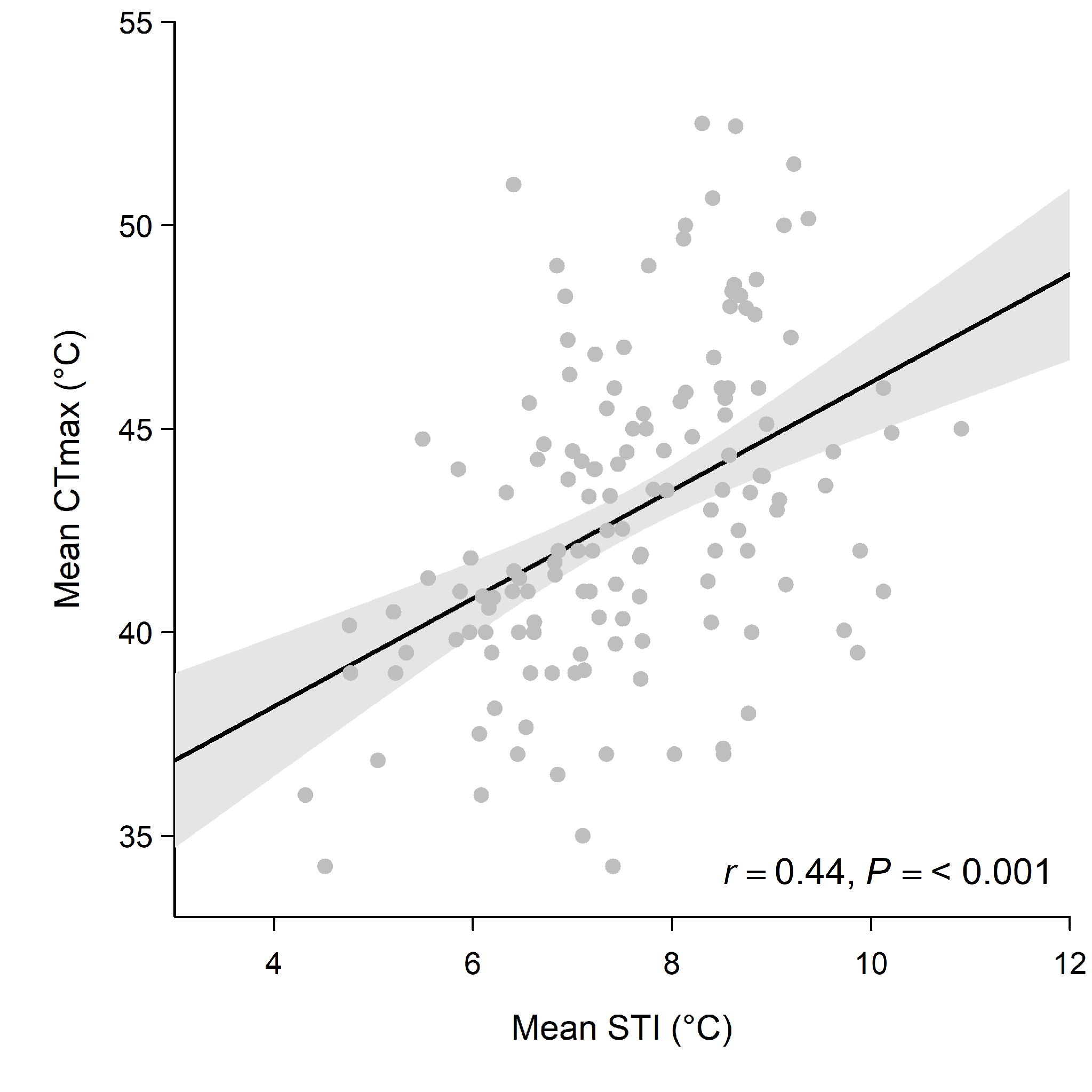

**Supplementary Figure 3. Association between distribution-based thermal niche position and physiological heat tolerance across the insect phylogeny.** Family-level species temperature index (STI)^1^ derived from the distribution of temperate forest insects in Central Europe, was positively associated with mean family-level critical thermal maximum (CTmax) measured in tropical insects sampled along two elevational gradients in Africa and South America^2^. Both datasets cover a broad spectrum of the insect phylogeny. Each point represents an insect family (n = 142), belonging to different orders across the phylogeny. The solid line shows the fitted linear relationship (Pearson’s *r* = 0.44, *P* < 0.001) and the shaded area the 95% confidence interval.

**Supplementary Table 2. GAMM analysis of community thermal niche position and breadth in relation to canopy treatment, elevation and sampling period.** Generalized additive mixed models (GAMMs) based on 1,726 Malaise trap samples testing the effects of canopy treatment (gap versus non-gap), elevation and sampling period, represented by the mean day of year of each sampling period, on community thermal niche position and breadth. Community niche position was calculated as the biomass-weighted mean Species Temperature Index (STI) of all species in a sample, and niche breadth as the biomass-weighted standard deviation of STI values. Patch, region and year were included as random effects to account for the experimental design and repeated sampling within patches. Significant results are shown in bold.

|  |  | **Estimate** | **Std. Error** | **t value** | **Pr(>\|t\|)** |
| --- | --- | --- | --- | --- | --- |
| Niche position | (Intercept) | 7.61 | 0.28 | 27.20 | <0.001 |
|  | **Gap vs. Non-gap** | **-0.10** | **0.04** | **-2.26** | **0.02** |
|  | **Elevation** | **-7.46e-04** | **3.49e-04** | **-2.14** | **0.03** |
|  | **s(season)** |  |  | **10.62** | **<0.001** |
|  | s(patch) |  |  | 0.09 | 0.15 |
|  | **s(region)** |  |  | **32.71** | **<0.001** |
|  | **s(year)** |  |  | **770.47** | **<0.001** |
| Niche breadth | (Intercept) | 1.29 | 0.05 | 24.81 | <0.001 |
|  | Gap vs. Non-gap | 2.32e-03 | 0.02 | 0.10 | 0.92 |
|  | Elevation | -3.65e-05 | 6.01e-05 | -0.61 | 0.54 |
|  | **s(season)** |  |  | **13.77** | **<0.001** |
|  | s(patch) |  |  | 0.04 | 0.33 |
|  | **s(region)** |  |  | **1.97** | **0.02** |
|  | s(year) |  |  | 22.86 | 0.00 |

**Supplementary Table 3. GAMM analysis of the phylogenetic component in community thermal niche position and niche breadth in relation to treatment, elevation and sampling period.** Generalized additive mixed models (GAMMs) based on 1,726 Malaise trap samples testing the effects of canopy treatment (gap versus non-gap), elevation and sampling period, represented by the mean day of year of each sampling period, on community thermal niche position and breadth. Community niche position was calculated as the biomass-weighted phylogenetic component of the mean Species Temperature Index (STI) of all species in a sample, and niche breadth as the biomass-weighted standard deviation of the phylogenetic component of STI values. Patch, region and year were included as random effects to account for the experimental design and repeated sampling within patches. Significant results are shown in bold.

|  |  | **Estimate** | **Std. Error** | **t value** | **Pr(>\|t\|)** |
| --- | --- | --- | --- | --- | --- |
| Thermal niche position | (Intercept) | 7.29 | 0.16 | 46.51 | <0.001 |
|  | **Gap vs. Non-gap** | **-0.05** | **0.03** | **-1.76** | **0.08** |
|  | Elevation | 2.33e-06 | 1.80e-04 | 0.01 | 0.99 |
|  | **s(season)** |  |  | **9.97** | **<0.001** |
|  | s(patch) |  |  | 0.07 | 0.26 |
|  | **s(region)** |  |  | **18.92** | **<0.001** |
|  | **s(year)** |  |  | **707.75** | **<0.001** |
| Thermal niche breadth | (Intercept) | 0.92 | 0.10 | 9.13 | <0.001 |
|  | **Gap vs. Non-gap** | **0.05** | **0.02** | **2.25** | **0.02** |
|  | Elevation | -5.55e-05 | 8.71e-05 | -0.64 | 0.52 |
|  | **s(season)** |  |  | **18.90** | **<0.001** |
|  | s(patch) |  |  | 0.13 | 0.09 |
|  | **s(region)** |  |  | **9.31** | **<0.001** |
|  | **s(year)** |  |  | **420.43** | **<0.001** |

**Supplementary Table 4. GAMM analysis of the species-specific component in community thermal niche position and niche breadth in relation to treatment, elevation and sampling period.** Generalized additive mixed models (GAMMs) based on 1,726 Malaise trap samples testing the effects of canopy treatment (gap versus non-gap), elevation and sampling period, represented by the mean day of year of each sampling period, on community thermal niche position and breadth. Community niche position was calculated as the biomass-weighted specific component of the mean Species Temperature Index (STI) of all species in a sample, and niche breadth as the biomass-weighted standard deviation of the specific component of STI values. Patch, region and year were included as random effects to account for the experimental design and repeated sampling within patches. Significant results are shown in bold.

|  |  | **Estimate** | **Std. Error** | **t value** | **Pr(>\|t\|)** |
| --- | --- | --- | --- | --- | --- |
| Thermal niche position | (Intercept) | 0.38 | 0.15 | 2.51 | 0.01 |
|  | Gap vs. Non-gap | -0.05 | 0.04 | -1.39 | 0.16 |
|  | **Elevation** | **-8.57e-04** | **2.19e-04** | **-3.91** | **<0.001** |
|  | **s(season)** |  |  | **10.78** | **<0.001** |
|  | s(patch) |  |  | 0.05 | 0.28 |
|  | **s(region)** |  |  | **13.80** | **<0.001** |
|  | **s(year)** |  |  | **36.97** | **0.03** |
| Thermal niche breadth | (Intercept) | 1.09 | 0.04 | 28.94 | <0.001 |
|  | **Gap vs. Non-gap** | 4.47e-03 | 0.02 | 0.23 | 0.82 |
|  | Elevation | -7.07e-06 | 5.50e-05 | -0.13 | 0.90 |
|  | **s(season)** |  |  | **10.45** | **<0.001** |
|  | s(patch) |  |  | 9.83e-06 | 0.60 |
|  | **s(region)** |  |  | **2.90** | **<0.001** |
|  | s(year) |  |  | 3.43 | 0.13 |

**Supplementary Table 5. Relationship of morphological traits with thermal niche position.** Results of a linear model of the effects of body size, colour lightness and their interaction on thermal niche position. Analysis based on 4685 species, for which both thermal niche and morphological trait values (i.e. colour and body size) were available. Significant effects in bold.

|  | **Estimate** | **Std. Error** | **t value** | **Pr(>\|t\|)** |
| --- | --- | --- | --- | --- |
| (Intercept) | 7,06 | 0,11 | 66,24 | <0.001 |
| **Body size** | **-0,03** | **0,01** | **-2,32** | **0.02** |
| **Colour lightness** | **-1,31** | **0,29** | **-4,59** | **<0.001** |
| **Body size × Colour lightness** | **0,26** | **0,03** | **8,53** | **<0.001** |

**Supplementary Table 6. Relationship of morphological traits with thermal niche position accounting for phylogenetic relatedness.** Phylogenetic generalized least-squares (PGLS) model of the effects of body size, colour lightness and their interaction on thermal niche position using a free Pagel’s λ accounting for shared evolutionary history among species. with Pagel’s λ estimated by maximum likelihood (λ = 0.55, 95% CI = 0.49–0.60). Analysis based on 4685 species, for which both thermal niche and morphological trait values (i.e. colour and body size) were available.

|  | **Estimate** | **Std. Error** | **t value** | **Pr(>\|t\|)** |
| --- | --- | --- | --- | --- |
| (Intercept) | 7.52 | 0.58 | 13.02 | <0.001 |
| Body size | 0.02 | 0.01 | 1.53 | 0.13 |
| Colour lightness | -0.05 | 0.27 | -0.2 | 0.84 |
| Body size × Colour lightness | 0.04 | 0.03 | 1.45 | 0.15 |

**Supplementary Table 7. Biomass responses to canopy gaps.** Gap-to-non-gap biomass ratios for community thermal niche position and breadth estimates >0 indicate higher biomass in canopy gaps relative to non-gap sites. Estimates are based on 1,726 Malaise trap samples. Niche position estimates were based on 4915 species, whereas niche breadth estimates were based on 4900 species because niche breadth could not be estimated for species occurring in only a single grid cell. Values show the estimate, standard error (SE), degrees of freedom (df), 95% confidence intervals, t-ratio and *P* value. Significant effects are shown in bold.

|  | **estimate** | **SE** | **df** | **lower.CL** | **upper.CL** | **t.ratio** | **p.value** |
| --- | --- | --- | --- | --- | --- | --- | --- |
| Niche Position | 0.67 | 0.05 | 14469.24 | 0.58 | 0.77 | 13.37 | <0.001 |
| Niche Breadth | 0.66 | 0.05 | 14350.45 | 0.56 | 0.76 | 13.17 | <0.001 |

**Supplementary Table 8. Differences in biomass responses from the overall canopy-gap effect across thermal niche categories.** Category-specific gap-responses for community thermal niche position and breadth showing the deviation from each category from the main biomass effect in gaps. Estimates >0 indicate higher biomass in canopy gaps compared to the overall effect and ratios <0 lower biomass relative to the overall gap effect. Estimates are based on 1,726 Malaise trap samples. Values show the estimated contrast per category, standard error (SE), degrees of freedom (df), 95% confidence intervals, t-ratio and *P* value. Significant differences from the overall effect are shown in bold.

|  | **Category** | **Estimate** | **SE** | **df** | **lowerCL** | **upperCL** | **t.ratio** | **p.value** |
| --- | --- | --- | --- | --- | --- | --- | --- | --- |
| Niche position | cold | -0.05 | 0.02 | 14469.24 | -0.10 | 3.24e-03 | -2.24 | 0.030 |
|  | **medium** | **0.18** | **0.02** | **14469.24** | **0.13** | **0.24** | **8.74** | **<0.001** |
|  | **warm** | **-0.14** | **0.02** | **14469.24** | **-0.19** | **-0.09** | **-6.50** | **<0.001** |
| Niche breadth | **narrow** | **-0.26** | **0.02** | **14350.45** | **-0.30** | **-0.21** | **-13.27** | **<0.001** |
|  | medium | -0.04 | 0.02 | 14350.45 | -0.08 | 0.01 | -1.99 | 0.050 |
|  | **wide** | **0.29** | **0.02** | **14350.45** | **0.25** | **0.34** | **15.25** | **<0.001** |

**Supplementary Table 9. Robustness analysis of the quadratic relationship between thermal niche position and niche breadth across minimum sample-size thresholds.** Models were fitted after excluding taxa with fewer than 10–250 GBIF occupied grid cells (GBIF threshold), with the effect of squared thermal niche position reported for each threshold. Results remained robust after exclusion of species with limited detection rates. n_taxa_ = number of species considered. Significant results are shown in bold.

| **GBIF threshold** | **n_taxa_** | **Estimate** | **Std. Error** | **t value** | **Pr(>\|t\|)** |
| --- | --- | --- | --- | --- | --- |
| **10** | **4798** | **-0.01** | **3.18e-04** | **-28.43** | **<0.001** |
| **20** | **4659** | **-0.01** | **3.15e-04** | **-28.99** | **<0.001** |
| **30** | **4483** | **-0.01** | **3.12e-04** | **-30.05** | **<0.001** |
| **40** | **4335** | **-0.01** | **3.15e-04** | **-30.56** | **<0.001** |
| **50** | **4193** | **-0.01** | **3.17e-04** | **-30.89** | **<0.001** |
| **60** | **4048** | **-0.01** | **3.21e-04** | **-31.32** | **<0.001** |
| **70** | **3909** | **-0.01** | **3.24e-04** | **-31.13** | **<0.001** |
| **80** | **3759** | **-0.01** | **3.28e-04** | **-30.94** | **<0.001** |
| **90** | **3603** | **-0.01** | **3.35e-04** | **-30.96** | **<0.001** |
| **100** | **3468** | **-0.01** | **3.40e-04** | **-30.43** | **<0.001** |
| **110** | **3340** | **-0.01** | **3.46e-04** | **-30.18** | **<0.001** |
| **120** | **3237** | **-0.01** | **3.52e-04** | **-29.69** | **<0.001** |
| **130** | **3143** | **-0.01** | **3.59e-04** | **-29.63** | **<0.001** |
| **140** | **3035** | **-0.01** | **3.67e-04** | **-29.39** | **<0.001** |
| **150** | **2947** | **-0.01** | **3.74e-04** | **-28.89** | **<0.001** |
| **160** | **2845** | **-0.01** | **3.81e-04** | **-28.28** | **<0.001** |
| **170** | **2771** | **-0.01** | **3.87e-04** | **-27.83** | **<0.001** |
| **180** | **2683** | **-0.01** | **3.93e-04** | **-27.21** | **<0.001** |
| **190** | **2607** | **-0.01** | **3.98e-04** | **-26.62** | **<0.001** |
| **200** | **2517** | **-0.01** | **4.09e-04** | **-26.24** | **<0.001** |
| **210** | **2456** | **-0.01** | **4.14e-04** | **-25.82** | **<0.001** |
| **220** | **2386** | **-0.01** | **4.20e-04** | **-25.27** | **<0.001** |
| **230** | **2317** | **-0.01** | **4.27e-04** | **-24.42** | **<0.001** |
| **240** | **2256** | **-0.01** | **4.36e-04** | **-23.55** | **<0.001** |
| **250** | **2186** | **-0.01** | **4.43e-04** | **-22.55** | **<0.001** |

**Supplementary Table 10. Robustness analysis of phylogenetic conservatism of realized niche position.** Pagel’s λ was calculated after excluding taxa with fewer than 10–250 occupied GBIF grid cells (GBIF threshold) from the phylogeny. Results remained robust after exclusion of species with limited detection rates. n_taxa_ = number of species considered. Significant results are shown in bold.

| **GBIF threshold** | **n_taxa_** | **Pagel’s λ** | **p-value** |
| --- | --- | --- | --- |
| **10** | **4798** | **0.57** | **<0.001** |
| **20** | **4659** | **0.57** | **<0.001** |
| **30** | **4483** | **0.58** | **<0.001** |
| **40** | **4335** | **0.59** | **<0.001** |
| **50** | **4193** | **0.59** | **<0.001** |
| **60** | **4048** | **0.57** | **<0.001** |
| **70** | **3909** | **0.58** | **<0.001** |
| **80** | **3759** | **0.59** | **<0.001** |
| **90** | **3603** | **0.59** | **<0.001** |
| **100** | **3468** | **0.59** | **<0.001** |
| **110** | **3340** | **0.59** | **<0.001** |
| **120** | **3237** | **0.58** | **<0.001** |
| **130** | **3143** | **0.58** | **<0.001** |
| **140** | **3035** | **0.59** | **<0.001** |
| **150** | **2947** | **0.59** | **<0.001** |
| **160** | **2845** | **0.60** | **<0.001** |
| **170** | **2771** | **0.61** | **<0.001** |
| **180** | **2683** | **0.60** | **<0.001** |
| **190** | **2607** | **0.61** | **<0.001** |
| **200** | **2517** | **0.60** | **<0.001** |
| **210** | **2456** | **0.61** | **<0.001** |
| **220** | **2386** | **0.61** | **<0.001** |
| **230** | **2317** | **0.62** | **<0.001** |
| **240** | **2256** | **0.61** | **<0.001** |
| **250** | **2186** | **0.62** | **<0.001** |

**Supplementary Table 11. Robustness analysis of phylogenetic conservatism of realized niche breadth.** Pagel’s λ was calculated after excluding taxa with fewer than 10–250 occupied GBIF grid cells (GBIF threshold) from the phylogeny. Results remained robust after exclusion of species with limited detection rates. n_taxa_ = number of species considered. Significant results are shown in bold.

| **GBIF threshold** | **n_taxa_** | **Pagel’s λ** | **p-value** |
| --- | --- | --- | --- |
| **10** | **4798** | **0.39** | **<0.001** |
| **20** | **4659** | **0.40** | **<0.001** |
| **30** | **4483** | **0.42** | **<0.001** |
| **40** | **4335** | **0.43** | **<0.001** |
| **50** | **4193** | **0.43** | **<0.001** |
| **60** | **4048** | **0.43** | **<0.001** |
| **70** | **3909** | **0.43** | **<0.001** |
| **80** | **3759** | **0.44** | **<0.001** |
| **90** | **3603** | **0.43** | **<0.001** |
| **100** | **3468** | **0.44** | **<0.001** |
| **110** | **3340** | **0.45** | **<0.001** |
| **120** | **3237** | **0.47** | **<0.001** |
| **130** | **3143** | **0.48** | **<0.001** |
| **140** | **3035** | **0.48** | **<0.001** |
| **150** | **2947** | **0.49** | **<0.001** |
| **160** | **2845** | **0.50** | **<0.001** |
| **170** | **2771** | **0.49** | **<0.001** |
| **180** | **2683** | **0.49** | **<0.001** |
| **190** | **2607** | **0.49** | **<0.001** |
| **200** | **2517** | **0.50** | **<0.001** |
| **210** | **2456** | **0.50** | **<0.001** |
| **220** | **2386** | **0.51** | **<0.001** |
| **230** | **2317** | **0.51** | **<0.001** |
| **240** | **2256** | **0.51** | **<0.001** |
| **250** | **2186** | **0.50** | **<0.001** |

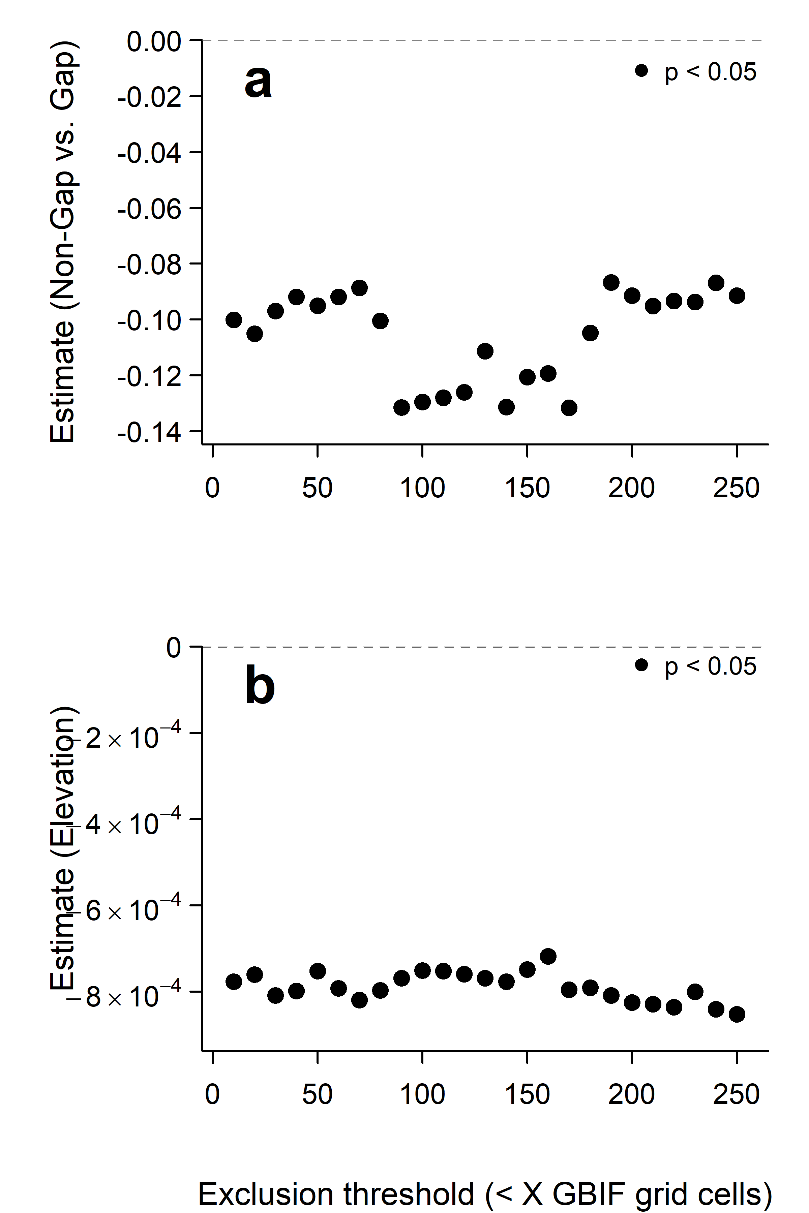

**Supplementary Figure 4. Robustness analysis of GAM estimates of community thermal niche position across minimum occurrence thresholds.** GAMs were fitted for (a) treatment and (b) elevation using community weighted thermal niche position from species occurring in more than the indicated number of GBIF grid cells. Points show model estimates, with point colour indicating statistical significance (black = significant, gray = non-significant). Consistent estimates across increasing occurrence thresholds indicate that the results are robust to variation in GBIF sampling intensity.

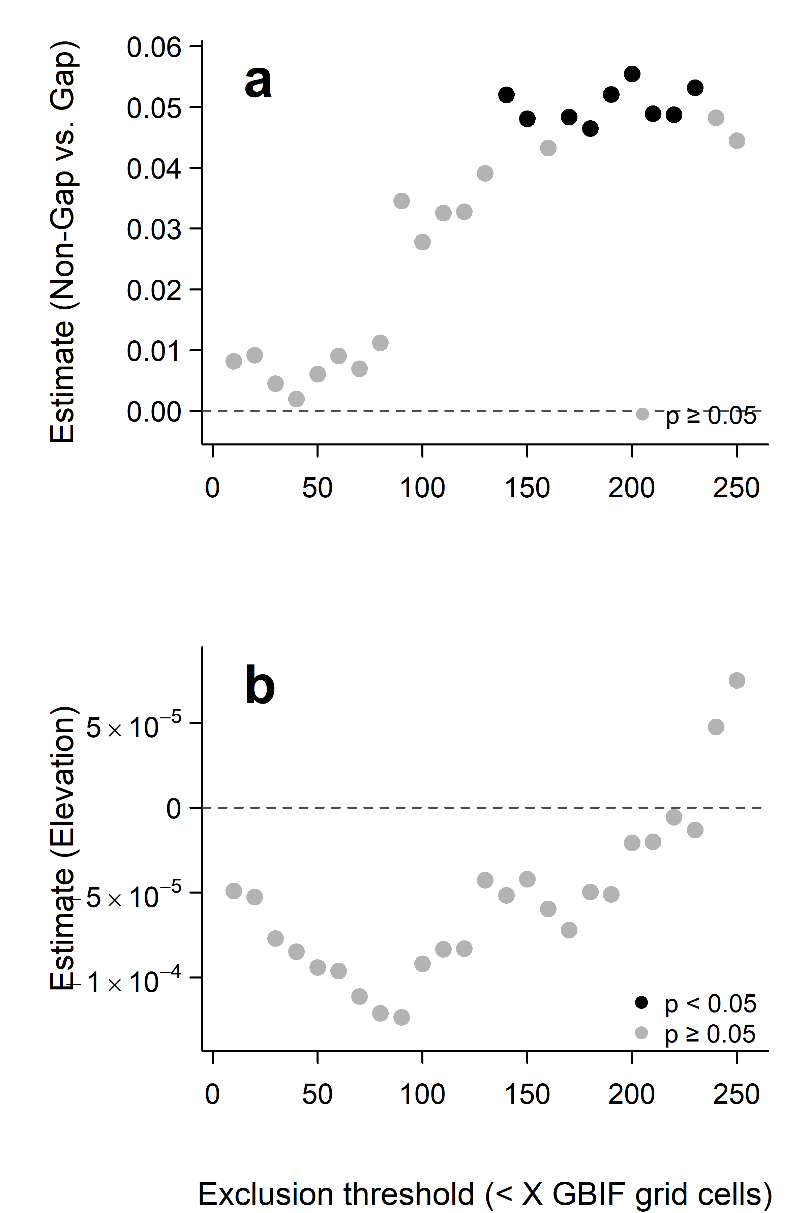

**Supplementary Figure 5. Robustness analysis of GAM estimates of community thermal niche breadth across minimum occurrence thresholds.** GAMs were fitted for (a) treatment and (b) elevation using community weighted thermal niche breadth from species occurring in more than the indicated number of GBIF grid cells. Points show model estimates, with point colour indicating statistical significance (black = significant, gray = non-significant). Consistent estimates across increasing occurrence thresholds indicate that the results are robust to variation in GBIF sampling intensity.

**Image sources and licences for Extended Data Fig. 1**

Images used in Extended Data Fig. 1 were obtained from publicly available biodiversity observation platforms and are reproduced under the licences indicated below. Access to all sources was checked on 25 August 2026.

**Tipula paludosa.** Noel, Michel (michel_du_lac_de_creteil). (2026). Observation of *Tipula paludosa*. iNaturalist. <https://www.inaturalist.org/observations/356589101>. CC BY-NC 4.0.

**Asthena albulata.** Helitas, Nicolas (nicolashelitas). (2026). Observation of *Asthena albulata*. iNaturalist. <https://www.inaturalist.org/observations/349357014>. CC BY-NC 4.0.

**Stenotus binotatus.** Full name not given (adwphotog). (2026). Observation of *Stenotus binotatus*. iNaturalist. <https://www.inaturalist.org/observations/333553801>.

**Dascillus cervinus.** Waterman, Helen (helenwaterman). Observation of *Dascillus cervinus*. iNaturalist. <https://www.inaturalist.org/observations/371743038>. CC BY 4.0.

**Absyrtus vivinator.** Kvinnesland, Arnt. (2024). Observation of *Absyrtus vivinator*. Artsobservasjoner. <https://www.artsobservasjoner.no/Image/2642120>. No licence stated.

**Vespa crabro.** Maculan, Piermario (pilmar). (2026). Observation of *Vespa crabro*. iNaturalist. <https://www.inaturalist.org/observations/335526122>. Public domain.

**Smerinthus ocellata.** Full name not given (dn314). (2026). Observation of *Smerinthus ocellata*. iNaturalist. <https://www.inaturalist.org/observations/349489710>. CC BY 4.0.

**Carabus coriaceus.** Full name not given (linc_w). (2026). Observation of *Carabus coriaceus*. iNaturalist. <https://www.inaturalist.org/observations/333593953>. CC BY-NC 4.0.

**Cydia pactolana.** Schneider, Katrin. (2023). Observation of *Cydia pactolana*. enjoynature.net. <https://enjoynature.net/natur.dll/5-G1rhlGI7q0tq5gNDqE-nFZ3fy/>. CC BY-SA.

**Empis chioptera.** Kvinnesland, Arnt. (2026). Observation of *Empis chioptera*. Artsobservasjoner. <https://mobil.artsobservasjoner.no/sighting/40547519>. CC BY.

**Phalacrus fimetarius.** Belgers, Dick. (2009). Observation of *Phalacrus fimetarius*. Observation.org. <https://observation.org/observation/46291766/>. CC BY-NC-ND.
